# SOX4 remodels epithelial/fibroblast communication through the PRSS3/F2R signaling in gastric cancer

**DOI:** 10.64898/2026.12.08.772371

**Authors:** Gengyi Zou, Katsuhiro Yoshimura, Yibo Fan, Aryanasingh Bhati, Bansi Vanparia, Enyu Dai, Ruiping Wang, Melissa P. Pizzi, Kohei Yamashita, Shan Shao, Ailing Scott, Jiankang Jin, Mingjie Wang, Matheus Sewastjanow-Silva, Xiaodan Yao, Calena Brown, Liyong Zeng, Xiang Tang, Xianglin Wang, Xinyue Tao, Rebecca Waters, Shumei Song, Linghua Wang, Shilpa S. Dhar, Jaffer A. Ajani

## Abstract

Cancer-associated fibroblasts (CAFs) are major determinants of gastric cancer progression and therapeutic resistance, yet how tumor-intrinsic oncogenic programs that actively drive fibroblast remodeling remains poorly understood. Here, we identified SOX4 as a previously unrecognized regulator of epithelial–fibroblast communication that extends its oncogenic function beyond tumor cells to shape the stromal microenvironment.

Using integrated analyses of patient cohorts, orthotopic mouse models, single-cell and spatial transcriptomics, epigenomic profiling, and functional perturbation studies, we demonstrate that SOX4 promotes gastric cancer progression by remodeling epithelial–fibroblast communication. SOX4 overexpression accelerated primary tumor growth, ascites formation, peritoneal dissemination, and metastatic progression, whereas *SOX4* depletion markedly suppressed these phenotypes. Single-cell and spatial transcriptomic analyses revealed that SOX4-high tumors were characterized by increased CAF enrichment, epithelial–fibroblast interactions, and inflammatory stromal remodeling.

Mechanistically, integrated CUT&RUN, ATAC-seq, and transcriptomic analyses uncovered an epigenetically regulated the SOX4–YAP1–TEAD1 transcriptional program that activated *PRSS3* expression. We further identified a previously unrecognized PRSS3–F2R proteinase–GPCR signaling axis that mediates epithelial – fibroblast communication and reprogramed fibroblasts toward a CAF-like inflammatory phenotype. Genetic or pharmacologic disruption of this pathway attenuated fibroblast activation and inflammatory cytokine production.

Finally, we demonstrated that the clinically approved cardiovascular drug Vorapaxar, a selective PAR1 (F2R) antagonist, disrupted tumor–CAF communication, suppressed gastric cancer progression, and diminished CAF-associated inflammatory signaling in vivo, supporting drug repurposing as a therapeutic strategy.

Together, these findings redefine SOX4 as a coordinator of tumor–stromal communication rather than a tumor-intrinsic oncogenic factor, identify a therapeutically tractable proteinase–GPCR signaling mechanism linking tumor cells to CAF activation, and provide a conceptual framework for targeting tumor–CAF crosstalk rather than tumor cells alone in gastric cancer.

## INTRODUCTION

Gastric cancer remains one of the leading causes of cancer-related mortality worldwide despite recent advances in diagnosis and treatment^1^. Patients with advanced gastric cancer frequently develop peritoneal dissemination, distant metastases, and therapeutic resistance, all of which contribute to poor clinical outcomes^2^. Increasing evidence suggests that tumor progression is not solely determined by cancer cell-intrinsic alterations but is profoundly influenced by interactions between malignant cells and the tumor microenvironment^3,4^.

Among the diverse stromal components within the tumor microenvironment, cancer-associated fibroblasts (CAFs) represent one of the most abundant and functionally important cell population^5,6^. CAFs contribute to extracellular matrix remodeling, angiogenesis, immune regulation, therapeutic resistance, and metastatic dissemination through the secretion of cytokines, chemokines, and growth factors^6–8^. Increasing evidence indicates that reciprocal interactions between tumor cells and CAFs play critical role in shaping the tumor microenvironment and promoting cancer progression^9^. However, the molecular mechanisms by which gastric cancer cells establish and maintain a CAF-enriched microenvironment remain incompletely understood.

SOX4 is a developmental transcription factor implicated in multiple aspects of tumor biology, including epithelial–mesenchymal transition, stemness, metastasis, and therapeutic resistance^10–12^. Elevated SOX4 expression has been associated with poor prognosis across multiple cancer types, including gastric cancer^13–15^. Although previous studies have primarily focused on tumor cell-intrinsic functions of SOX4, emerging evidence suggests that developmental transcription factors may also influence stromal remodeling and intercellular communication within the tumor microenvironment^13,14^. Whether SOX4 regulates tumor–stromal interactions in gastric cancer remain largely unknown.

In the present study, we integrated human clinical specimens, single-cell transcriptomics, spatial transcriptomics, gastric cancer cell lines established from transgenic mouse gastric tissues, patient-derived gastric cancer cell lines, and functional perturbation experiments to investigate the role of SOX4 in tumor–stromal communication. We demonstrate that SOX4 promotes gastric cancer progression through activation of a fibroblast-enriched tumor microenvironment. Mechanistically, SOX4 cooperates with the YAP1–TEAD1 transcriptional complex to induce *PRSS3* expression, thereby activating F2R-dependent signaling in fibroblasts and promoting CAF-associated inflammatory programs. Importantly, our findings identify the PRSS3–F2R axis as a druggable proteinase–GPCR signaling pathway that mediates tumor–CAF crosstalk^16^. Unlike conventional therapeutic strategies that primarily target malignant cells, our study highlights a therapeutic paradigm focused on disrupting the stromal support network required for tumor progression. These findings provide mechanistic insight into epithelial–fibroblast communication in gastric cancer and establish tumor–CAF crosstalk as a potential therapeutic vulnerability in SOX4-high tumors.

## RESULTS

### SOX4 is upregulated in gastric cancer and associates with disease progression and poor clinical outcomes

To investigate the clinical significance of SOX4 in gastric cancer, we first analyzed SOX4 protein expression in an institutional cohort of resected gastric cancer specimens using immunohistochemistry (IHC). A total of 261 tumors were collected, and 228 cases were included for downstream analysis after excluding samples with insufficient tissue or clinical information (**Fig. 1A**). SOX4 protein expression exhibited heterogeneous nuclear staining patterns ranging from absent to strong intensity (**Fig. 1B**). H-scores analysis revealed a broad distribution of SOX4 expression across tumors (**Supplementary Fig. S1A**), and the receiver operating characteristic (ROC) curve analysis against overall survival identified an optimal H-score cutoff of 78.0 (**Supplementary Fig. S1B**). For survival analyses, patients were stratified into SOX4-high and SOX4-low groups at the median H-score.

**Figure 1.**
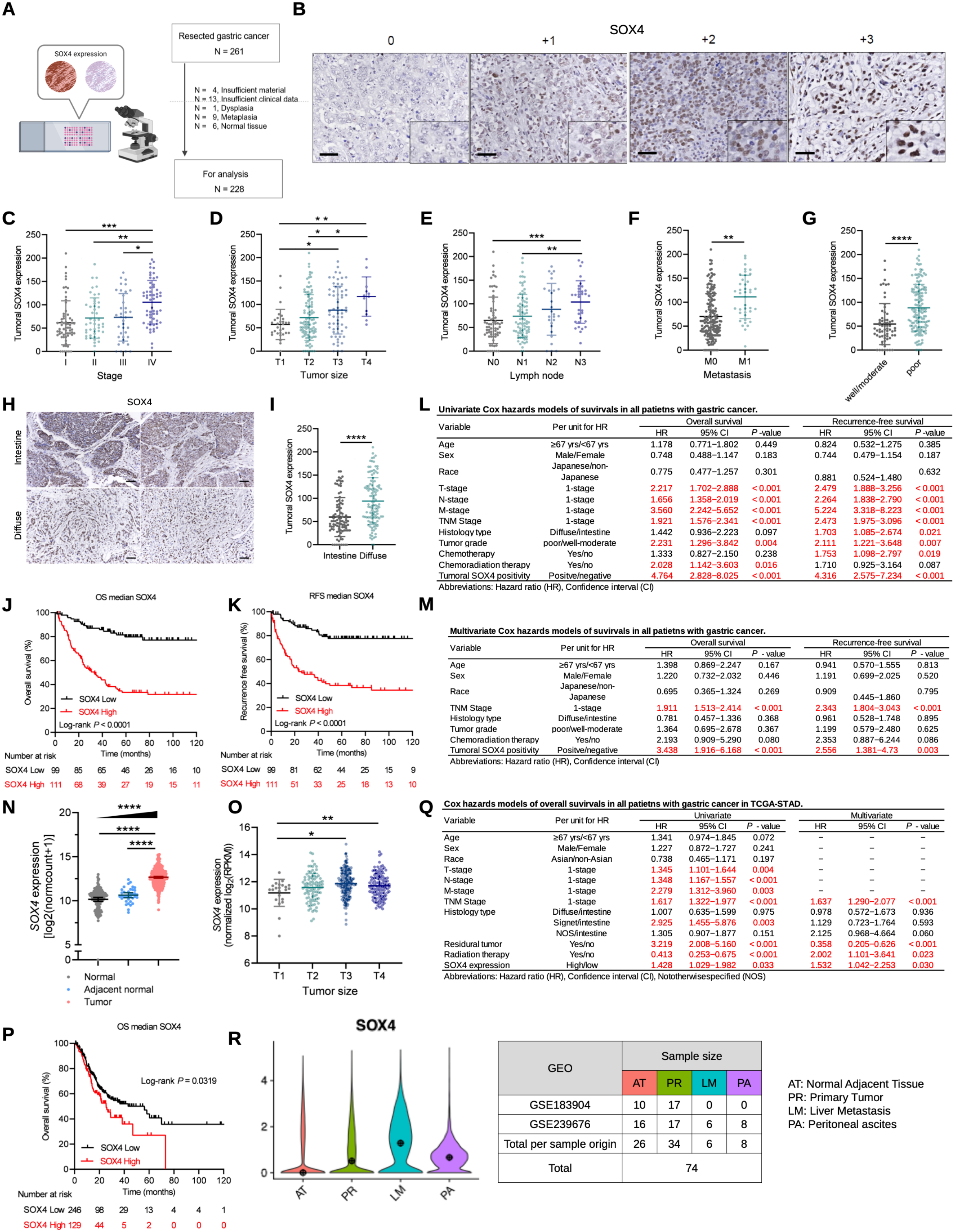
SOX4 is upregulated in gastric cancer and correlates with aggressive clinicopathologic features and poor prognosis. **(A)** Study design and cohort selection. A total of 261 resected gastric cancer specimens were collected for tissue microarray analysis. After excluding cases with insufficient material or clinical data, 228 cases were included for downstream analysis. **(B)** Representative immunohistochemistry (IHC) images showing *SOX4* expression in gastric cancer tissues with increasing staining intensity (0 to +3). **(C–I)** Association between SOX4 protein expression and clinicopathologic features in the institutional cohort, including tumor stage (**C**), tumor size (T stage; **D**), lymph node status (N stage; **E**), distant metastasis (**F**), tumor differentiation (**G**), and histological subtype (**H–I**). Statistical significance was determined using one-way ANOVA with post hoc multiple comparison tests for multi-group comparisons and unpaired two-tailed Student’s t-test for two-group comparisons. **(J–K)** Kaplan–Meier survival analysis of overall survival (OS; **J**) and recurrence-free survival (RFS; **K**) in the institutional cohort stratified by *SOX4* expression. Statistical significance was determined using the log-rank (Mantel–Cox) test. Survival data were unavailable for 19 of the 228 cases, which were therefore excluded from the survival analyses. **(L–M)** Univariate (**L**) and multivariate (**M**) Cox proportional hazards regression analyses of clinicopathologic variables and *SOX4* expression in the institutional cohort. **(N–Q)** Validation analyses in the TCGA-STAD cohort. (**N**) *SOX4* mRNA expression in normal tissue, adjacent to normal tissue, and tumor tissue. (**O**) Association between SOX4 expression and tumor size (T stage). (**P**) Kaplan–Meier analysis of OS. (**Q**) Univariate and multivariate Cox regression analyses. Statistical significance was determined using one-way ANOVA for multi-group comparisons, unpaired two-tailed Student’s t-test for two-group comparisons, and log-rank (Mantel–Cox) test for survival analyses. (R) *SOX4* expression across different tissue origins including normal adjacent tissue (AT), primary tumor (PR), liver metastasis (LM), and peritoneal ascites (PA) from GEO datasets (GSE183904 and GSE239676). Statistical significance was determined using one-way ANOVA with multiple post hoc comparison tests. Significance levels are indicated as follows: ns, not significant; \**P* < 0.05; \*\**P* < 0.01; \*\*\**P* < 0.001; \*\*\*\**P* < 0.0001.

We next examined the association between SOX4 protein expression and clinicopathologic characteristics within this institutional cohort. SOX4 expression increased significantly with advancing tumor stage (**Fig. 1C**), tumor size (T stage; **Fig. 1D**), and lymph node involvement (N stage; **Fig. 1E**). Moreover, tumors with distant metastases (M1) exhibited significantly higher SOX4 expression compared with non-metastatic tumors (M0) (**Fig. 1F**). Elevated SOX4 levels were also observed in poorly differentiated tumors relative to well or moderately differentiated tumors (**Fig. 1G**), indicating a strong association with aggressive tumor phenotypes. Consistent with histological classification, diffuse-type gastric cancers displayed significantly higher SOX4 expression than intestinal-type tumors (**Fig. 1H–1I**).

We then evaluated the prognostic significance of SOX4 expression in the institutional cohort. Kaplan–Meier survival analysis demonstrated that patients with high SOX4 expression had significantly shorter overall survival (OS) compared to those with low expression (log-rank P < 0.0001; **Fig. 1J**). Similarly, high SOX4 expression was associated with reduced recurrence-free survival (RFS) (**Fig. 1K**). Univariate Cox regression analysis identified SOX4 expression as a strong predictor of poor prognosis for both OS and RFS (**Fig. 1L**). Importantly, multivariate Cox regression confirmed that SOX4 remained an independent prognostic factor for both OS and RFS, independent of other clinical variables (**Fig. 1M**).

To independently validate these findings, we next analyzed SOX4 expression at the transcriptomic level using the TCGA-STAD cohort. Consistent with our protein-level observations, *SOX4* mRNA expression was significantly elevated in tumor tissues compared with normal and adjacent normal tissues (**Fig. 1N**), with a similar distribution pattern (**Supplementary Fig. S1C**). The ROC curve analysis further supported the predictive value of *SOX4* expression for patient survival (**Supplementary Fig. S1D**). Higher *SOX4* expression was also associated with increased tumor size (**Fig. 1O**) and significantly shorter OS (**Fig. 1P**). Cox regression analysis in the TCGA cohort confirmed that *SOX4* expression remained an independent prognostic factor (**Fig. 1Q**).

Finally, analysis of independent GEO datasets demonstrated that *SOX4* expression is progressively increased from normal adjacent tissues to primary tumors and is further elevated in metastatic lesions, including liver metastases and peritoneal ascites (**Fig. 1R**), supporting a potential role for SOX4 in tumor progression and metastases^17–19^.

### *SOX4* overexpression promotes tumor growth via microenvironment-dependent mechanisms

To determine the functional role of SOX4 in gastric cancer, we established doxycycline (DOX)-inducible SOX4 overexpression models. Efficient induction of SOX4 expression was confirmed at both the mRNA and protein levels in GA0518 cells (**Figs. 2A–B**). Baseline SOX4 expression across gastric cancer cell lines is shown in **Supplementary Fig. S2A**, supporting model selection. Notably, GA0518 and GA0804 are patient-derived gastric cancer cell lines established in our laboratory from malignant ascites, representing clinically relevant models of advanced peritoneal carcinoma^20^. Clinical annotation of the corresponding patient samples indicates advanced-stage disease with peritoneal dissemination at the time of ascites collection^20^. Prior studies further support the tumorigenic potential of ascites-derived models, with GA0518 showing strong in vivo tumor-forming capacity, supporting its use as a representative model^20^.

**Figure 2.**
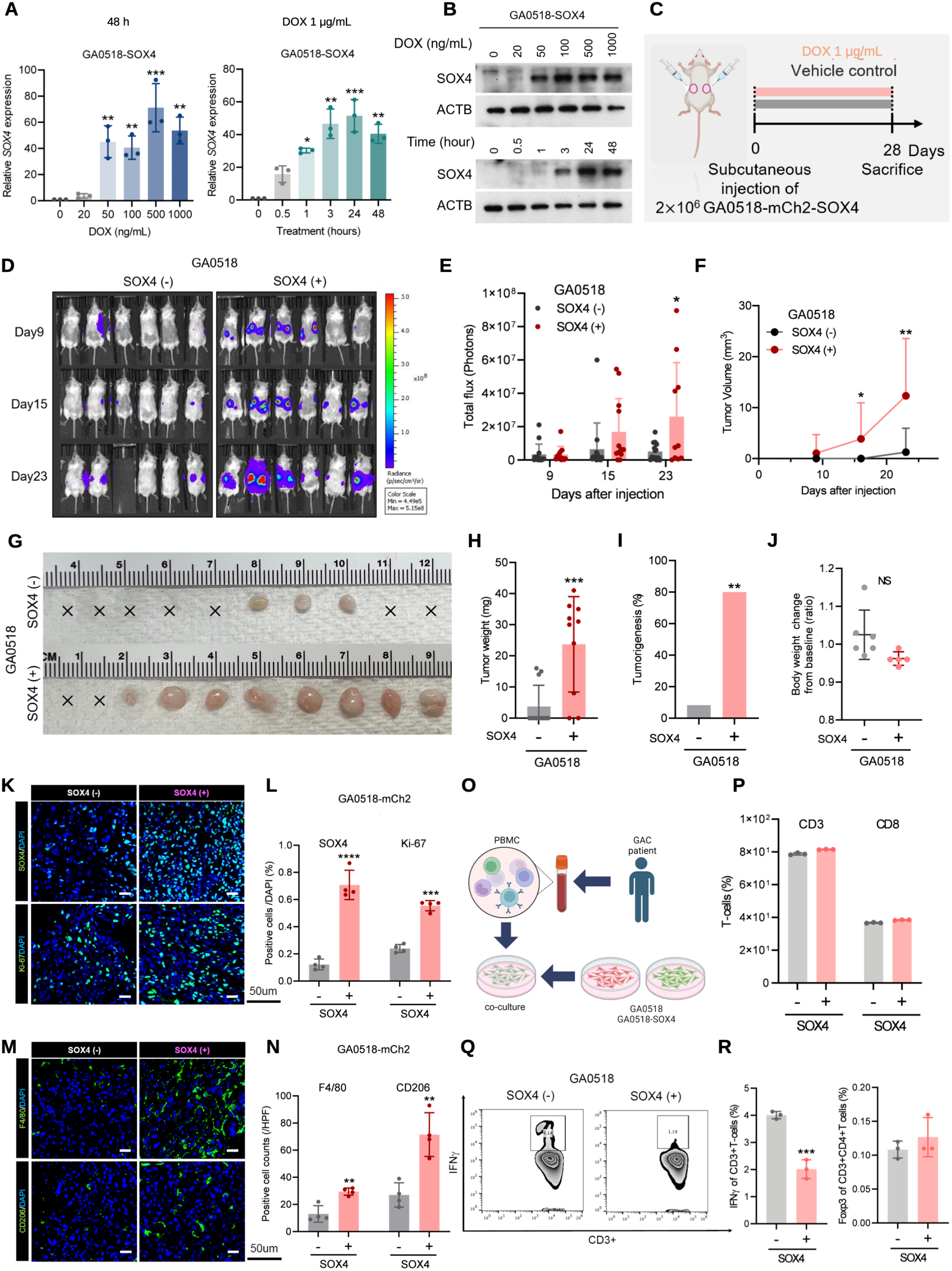
*SOX4* overexpression promotes tumor growth and remodels the tumor microenvironment in gastric cancer. **(A)** Relative *SOX4* mRNA expression following DOX treatment in GA0518 cells. **(B)** Western blot analysis showing SOX4 protein induction in a dose- and time-dependent manner. **(C)** Schematic of subcutaneous xenograft model using DOX-inducible SOX4-overexpressing GA0518 cells. **(D–E)** Representative bioluminescence imaging (**D**) and quantification of tumor burden (**E**) in control and SOX4-overexpressing groups. **(F)** Tumor growth curves over time. **(G)** Representative images of excised tumors. **(H–I)** Quantification of tumor weight (**H**) and tumor incidence (**I**). **(J)** Body weight measurements of mice. **(K)** Representative immunofluorescence images of SOX4 and Ki-67 staining. **(L)** Quantification of SOX4 and Ki-67-positive cells. **(M)** Representative immunofluorescence images of macrophage markers, including F4/80 and CD206. **(N)** Quantification of F4/80 and CD206-positive macrophages. **(O)** Schematic of co-culture experimental design. **(P)** Quantification of CD3 and CD8 positive T cell populations. **(Q)** Representative flow cytometry plots showing IFN-γ expression within CD3⁺ T cells co-cultured with control or SOX4-overexpressing GA0518 cells. **(R)** Quantification of the percentage of IFN-γ⁺ cells within the CD3⁺ T cell population. Quantification of the percentage of Foxp3⁺ cells within the CD3⁺CD4⁺ T cell population. Data are presented as mean ± SD. \**P* < 0.05; \*\**P* < 0.01; \*\*\**P* < 0.001; \*\*\*\**P* < 0.0001.

We first evaluated the effects of SOX4 overexpression in vitro. DOX treatment did not affect proliferation in control cells (**Supplementary Fig. S2B**). Consistently, SOX4 overexpression showed only modest effects on proliferation, migration, and tumor sphere formation (**Supplementary Figs. S2C–F**). Similar results were observed in AGS cells, where *SOX4* induction was confirmed (**Supplementary Figs. S3A–C**) but resulted in minimal changes in proliferation, migration, and tumorigenic assays (**Supplementary Figs. S3D–H**). These data indicate limited cell-autonomous effects of SOX4 under standard in vitro conditions.

In contrast, SOX4 overexpression markedly promoted tumor growth in vivo. In a subcutaneous xenograft model (**Fig. 2C**), SOX4-overexpressing tumors showed significantly increased tumor burden (**Figs. 2D–E**), accelerated growth (**Fig. 2F**), and increased tumor size and incidence at endpoint (**Figs. 2G–I**), without affecting body weight (**Fig. 2J**).

Consistent with enhanced tumor growth, SOX4 overexpression increased tumor cell proliferation in vivo, as indicated by Ki-67 staining (**Figs. 2K–L**). In addition, SOX4-overexpressing tumors exhibited increased infiltration of CD206⁺ macrophages (**Figs. 2M–N**), suggesting enrichment of immunosuppressive myeloid populations^21^. These findings, together with the limited in vitro effects, suggest that *SOX4*-driven tumor progression depends on interactions with the tumor microenvironment.

To further assess microenvironmental changes, we performed co-culture and flow cytometry analyses. No significant difference was observed in overall T cell abundance (**Figs. 2O–P**). However, SOX4 overexpression reduced the proportion of IFN-γ-producing CD3⁺ T cells (**Figs. 2Q–R**), suggesting impaired effector T-cell function^22^. The proportion of Foxp3⁺ cells within CD4⁺ T cells were not significantly changed, although a modest increasing trend was observed^23^.

Collectively, these results demonstrate that SOX4 overexpression has minimal cell-autonomous effects in vitro but strongly promotes tumor growth in vivo, supporting a microenvironment-dependent mechanism. These findings suggest that SOX4-driven tumor progression may be mediated through stromal interactions, which will be further investigated.

### *SOX4* depletion suppresses tumor progression in an orthotopic model of gastric cancer

To determine whether SOX4 is required for gastric cancer progression, we generated *SOX4* knockout GA0518 models and validated *SOX4* depletion at the protein level (**Supplementary Fig. S4A**). In vitro, SOX4 loss reduced cell growth and migration (**Supplementary Figs. S4B–D**) and was associated with decreased tumor sphere formation (**Supplementary Figs. S4E–F**), colony formation (**Supplementary Figs. S4G–H**), and ALDH-positive tumor cell populations (**Supplementary Figs. S4I–J**), indicating that SOX4 contributes to tumorigenic properties of GA0518 cells.

We next evaluated SOX4 loss in an orthotopic gastric cancer model^24^, which better reflects the clinical setting of gastric cancer progression than subcutaneous implantation (**Fig. 3A**). This model is particularly relevant because GA0518 was originally established from malignant ascites, allowing assessment of primary gastric tumor growth, ascites formation, and peritoneal dissemination^20^. Longitudinal bioluminescence imaging showed that *SOX4*-deficient tumors had reduced tumor burden compared with control tumors (**Figs. 3B–C**). At endpoint, *SOX4* knockout reduced tumor involvement in the stomach and omentum, as shown by gross images and tumor weight quantification (**Figs. 3D–E**). SOX4 loss also reduced ascites development and ascites volume (**Figs. 3F–G**), supporting a role for SOX4 in peritoneal disease progression. Consistent with these findings, mice bearing *SOX4*-deficient tumors showed significantly longer survival (**Fig. 3H**), while body weight remained comparable across groups (**Fig. 3I**).

**Figure 3.**
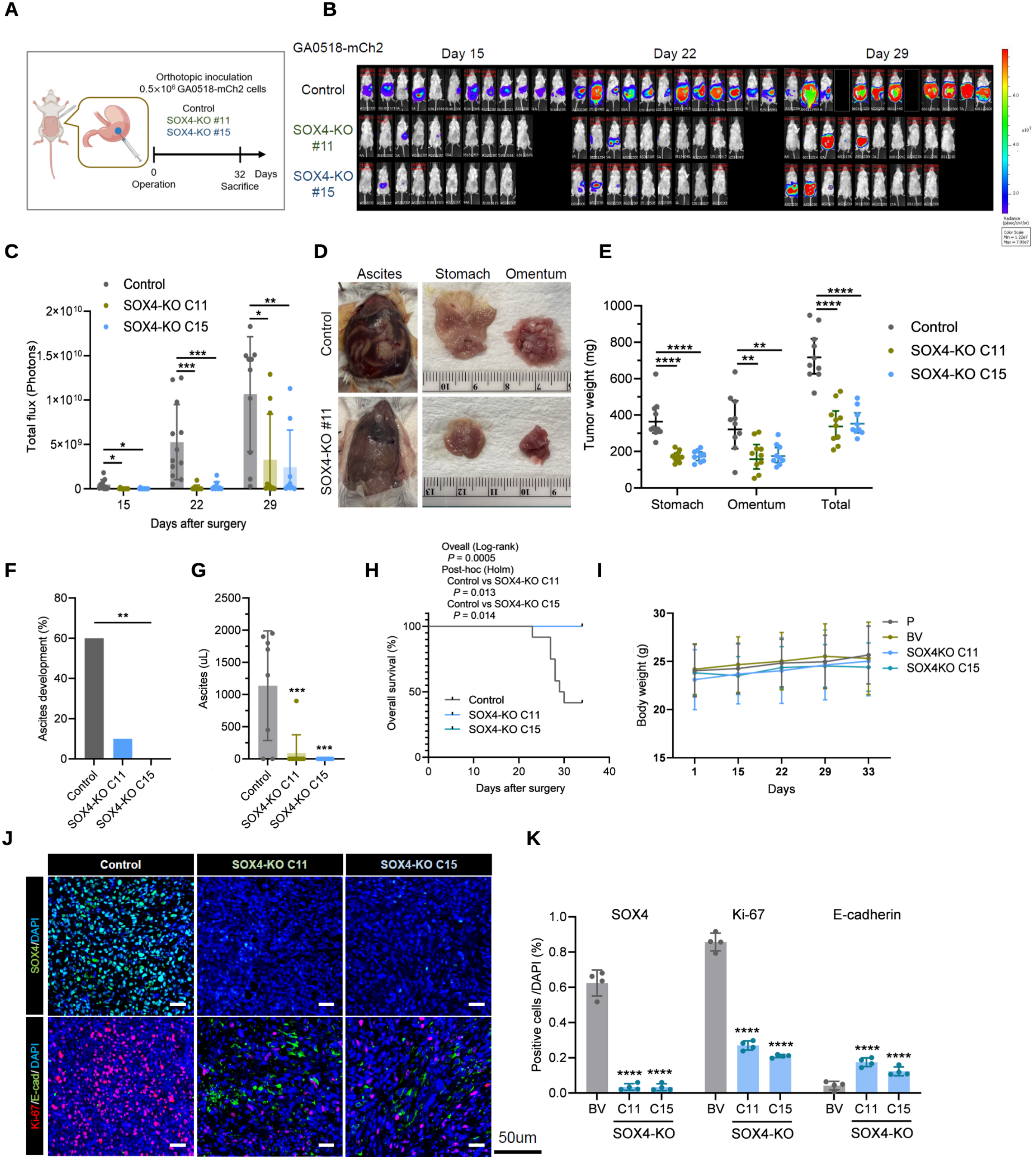
*SOX4* depletion suppresses orthotopic tumor growth, ascites formation, and peritoneal dissemination. **(A)** Schematic of the orthotopic gastric cancer model using control or *SOX4* knockout GA0518-mCh2 cells. **(B–C)** Representative bioluminescence images (**B**) and quantification of tumor burden over time (**C**) in mice bearing control or *SOX4* knockout tumors. **(D–E)** Representative gross images of ascites, gastric tumors, and omental lesions (**D**) and quantification of tumor weight in the stomach, omentum, and total tumor burden (**E**). **(F–G)** Quantification of ascites development (**F**) and ascites volume (**G**) in mice bearing control or *SOX4* knockout tumors. **(H)** Kaplan–Meier survival analysis of mice bearing control or *SOX4* knockout tumors. **(I)** Body weight measurements during tumor progression. **(J–K)** Representative immunofluorescence images (**J**) and quantification (**K**) of SOX4, Ki-67, and E-cadherin expression in control and *SOX4* knockout tumors. Data are presented as mean ± SD. \**P* < 0.05; \*\**P* < 0.01; \*\*\**P* < 0.001; \*\*\*\**P* < 0.0001.

Histological analysis further confirmed effective *SOX4* depletion in tumors and showed reduced Ki-67 positivity, together with increased E-cadherin expression, in *SOX4* knockout tumors (**Figs. 3J–K**). These findings indicate that SOX4 loss suppresses tumor growth and is associated with a less aggressive tumor phenotype in vivo.

We further examined microenvironmental changes associated with *SOX4* depletion. In omental lesions, *SOX4* knockout reduced CD206-positive macrophages and F4/80-positive macrophages (**Supplementary Figs. S5A–D**). Reduced F4/80-positive macrophage infiltration was also observed in gastric tumors (**Supplementary Figs. S5E–F**). In parallel, *SOX4* depletion was associated with increased IFN-γ-positive and granzyme B-positive CD8-positive T cell populations (**Supplementary Fig. S5G**), while circulating CD8-positive PBMCs were reduced (**Supplementary Fig. S5H**). Together, these results suggest that SOX4 loss suppresses orthotopic tumor progression and peritoneal dissemination, with associated changes in the tumor microenvironment. These findings further support a model in which SOX4-driven tumor progression depends, at least in part, on interactions with stromal and immune components within the tumor microenvironment.

### SOX4 is associated with CAF enrichment and enhanced epithelial–fibroblast communication

To investigate how SOX4 influences the tumor microenvironment, we first analyzed our previously published single-cell RNA-sequencing dataset derived from malignant ascites of patients with diffuse-type gastric adenocarcinoma (dGAC)^25,26^. UMAP visualization demonstrated that *SOX4* expression was predominantly observed in epithelial cells and fibroblasts (**Figs. 4A–C**). Stratification of patients according to clinical outcome further revealed elevated *SOX4* expression in tumors from patients with shorter survival compared with those with longer survival (**Figs. 4D–E**), suggesting an association between *SOX4* expression and adverse clinical outcomes.

**Figure 4.**
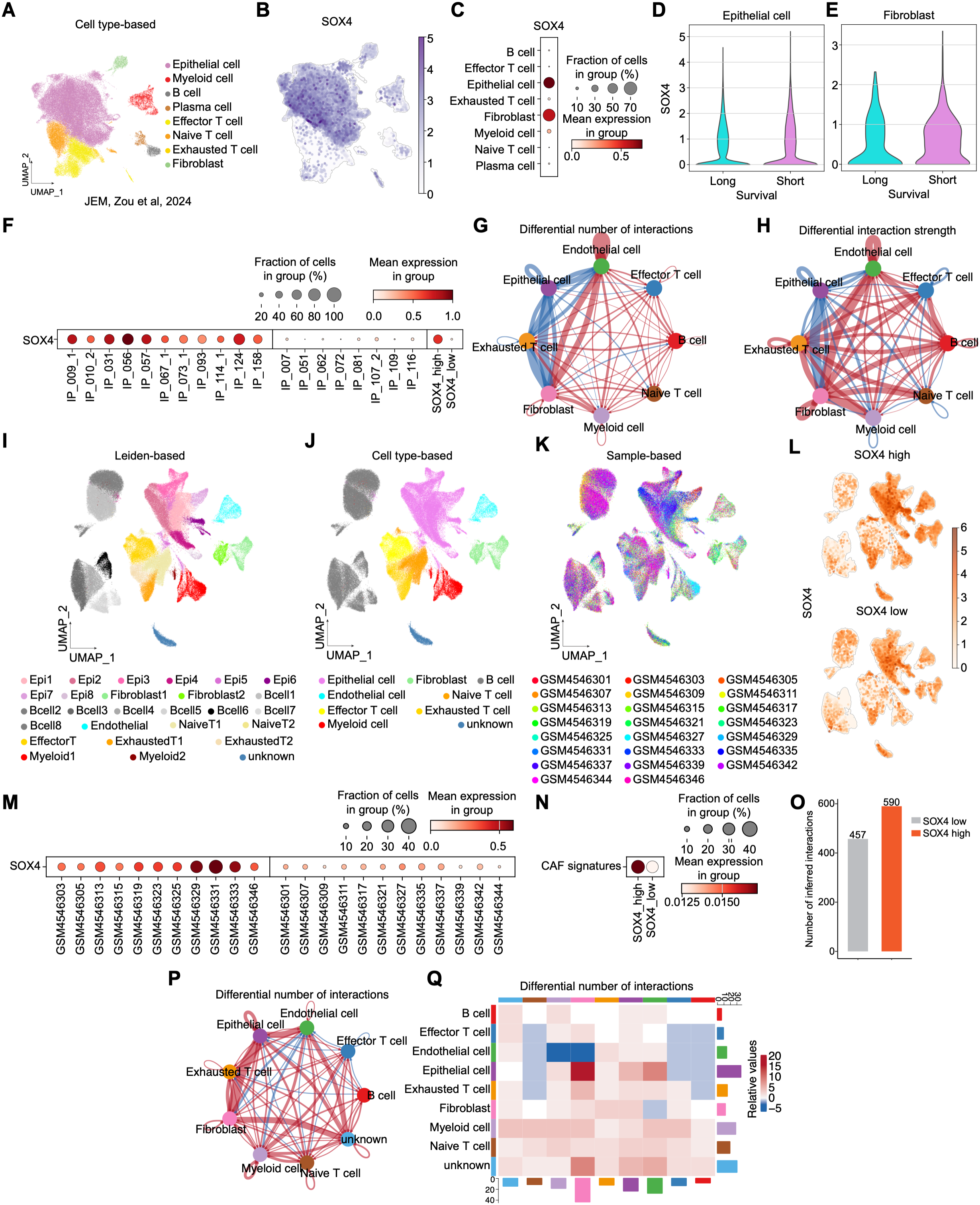
SOX4 is associated with CAF enrichment and epithelial–fibroblast communication in gastric cancer. **(A–B)** UMAP visualization of major cell populations (**A**) and *SOX4* expression distribution (**B**) in the single-cell RNA-sequencing cohort EGAS00001004443 derived from malignant ascites of patients with diffuse-type gastric adenocarcinoma (dGAC)^25^. **(C)** Dot plot showing *SOX4* expression across major cell populations. **(D–E)** Comparison of *SOX4* expression in epithelial (**D**) and fibroblast (**E**) populations stratified by patient survival status. **(F)** Stratification of samples from the EGAS00001004443 cohort into *SOX4*-high and *SOX4*-low groups based on *SOX4* expression levels in malignant epithelial cells. **(G–H)** CellChat analysis showing the number of inferred cellular interactions (**G**) and overall interaction strength (**H**) in *SOX4*-high and *SOX4*-low tumors. **(I–K)** UMAP visualization of cells grouped by Leiden clusters (**I**), annotated cell types (**J**), and individual patient samples (**K**) in the independent gastric cancer single-cell RNA-sequencing dataset GSE150290^28^. **(L–M)** *SOX4* expression distribution across major cell populations (**L**) and patient groups stratified according to epithelial *SOX4* expression levels (**M**) in GSE150290. **(N)** Comparison of CAF-associated signatures between *SOX4*-high and *SOX4*-low tumors in GSE150290. **(O)** CellChat analysis showing the overall number of inferred cellular interactions in *SOX4*-high and *SOX4*-low tumors from GSE150290. **(P)** Differential interaction network analysis between *SOX4*-high and *SOX4*-low tumors in GSE150290. **(Q)** Differential number of interactions between cell populations in GSE150290, highlighting increased epithelial–fibroblast communication in *SOX4*-high tumors. Data are presented as mean ± SD. \**P* < 0.05; \*\**P* < 0.01; \*\*\**P* < 0.001; \*\*\*\**P* < 0.0001.

Given that *SOX4* expression was enriched in both epithelial cells and fibroblasts and was associated with shorter patient survival, we next investigated whether elevated *SOX4* expression was linked to altered tumor–stromal communication. Patients were stratified into *SOX4*-high and *SOX4*-low groups based on *SOX4* expression levels in epithelial cells (**Fig. 4F**). CellChat analysis revealed that *SOX4*-low tumors exhibited reduced numbers of inferred cellular interactions (**Fig. 4G**) and lower overall interaction strength (**Fig. 4H**) compared with *SOX4*-high tumors, indicating that diminished *SOX4* expression is associated with weakened intercellular communication within the tumor microenvironment^27^.

To validate these observations in an independent cohort, we analyzed the publicly available gastric cancer single-cell RNA-sequencing dataset GSE150290^28^. Cell annotations were supported by canonical marker expression profiles (**Supplementary Figs. S6A–B**)^26^. UMAP visualization showed cells grouped by Leiden clusters (**Fig. 4I**), annotated major epithelial, fibroblast, endothelial, myeloid, B-cell, and T-cell populations (**Fig. 4J**), and their distribution across individual patient samples (**Fig. 4K**). Consistent with the dGAC ascites cohort, *SOX4* expression was predominantly observed in epithelial cells and fibroblasts (**Fig. 4L**). Patients were then stratified into *SOX4*-high and *SOX4*-low groups according to *SOX4* expression levels in malignant epithelial cells, as shown in the dot plot (**Fig. 4M**).

To determine whether SOX4 expression was associated with specific stromal programs, we compared *SOX4*-high and *SOX4*-low tumors in the GSE150290 cohort^28^. InferCNV analysis, using *SOX4*-low epithelial cells as the reference, revealed no major differences in the copy number profiles of *SOX4*-high epithelial cells (**Supplementary Fig. S6C–D**), indicating that subsequent differences were unlikely to be explained by distinct genomic backgrounds^29^. Notably, *SOX4*-high tumors exhibited significantly increased CAF-associated signatures (**Fig. 4N**). Further analysis demonstrated enrichment of multiple CAF subpopulations, including inflammatory CAFs (iCAFs), myofibroblastic CAFs (myCAFs), and antigen-presenting CAFs (apCAFs) (**Supplementary Fig. S6E**), suggesting a broad association between *SOX4* expression and fibroblast activation states^30^.

We next examined cell–cell communication networks within the same GSE150290 cohort^28^. CellChat analysis demonstrated an overall increase in cellular interactions in *SOX4*-high tumors (**Fig. 4O**)^27^. Differential interaction network analysis further revealed enhanced communication among multiple cellular compartments (**Fig. 4P**). Notably, epithelial–fibroblast interactions were markedly increased in SOX4-high tumors (**Fig. 4Q**), providing additional evidence that elevated SOX4 expression is associated with enhanced tumor–stromal communication and CAF-related remodeling of the tumor microenvironment.

Collectively, these findings demonstrate that elevated *SOX4* expression is associated with CAF enrichment and enhanced epithelial–fibroblast communication across independent gastric cancer single-cell datasets. Functional validation in genetically manipulated tumor models further supports a role for SOX4 in promoting CAF activation within the tumor microenvironment.

### *Sox4* knockdown remodels the spatial tumor microenvironment in vivo

To investigate whether Sox4 regulates tumor progression and stromal remodeling in the presence of an intact immune system, we generated *Sox4*-knockdown in *Cdh1*-deficient, Kras^G12D^-driven, *Trp53*-deficient (EKP) murine gastric cancer cells and confirmed efficient *Sox4* depletion at both the protein and mRNA levels (**Figs. 5A–B**)^26^. We first evaluated tumor growth using a subcutaneous transplantation model (**Fig. 5C**). *Sox4* knockdown significantly reduced tumor growth, as demonstrated by decreased tumor size and metastatic burden at endpoint (**Figs. 5D–E**). Immunofluorescence staining further confirmed reduced *SOX4* expression in EKP sh*Sox4* tumors (**Fig. 5F**).

**Figure 5.**
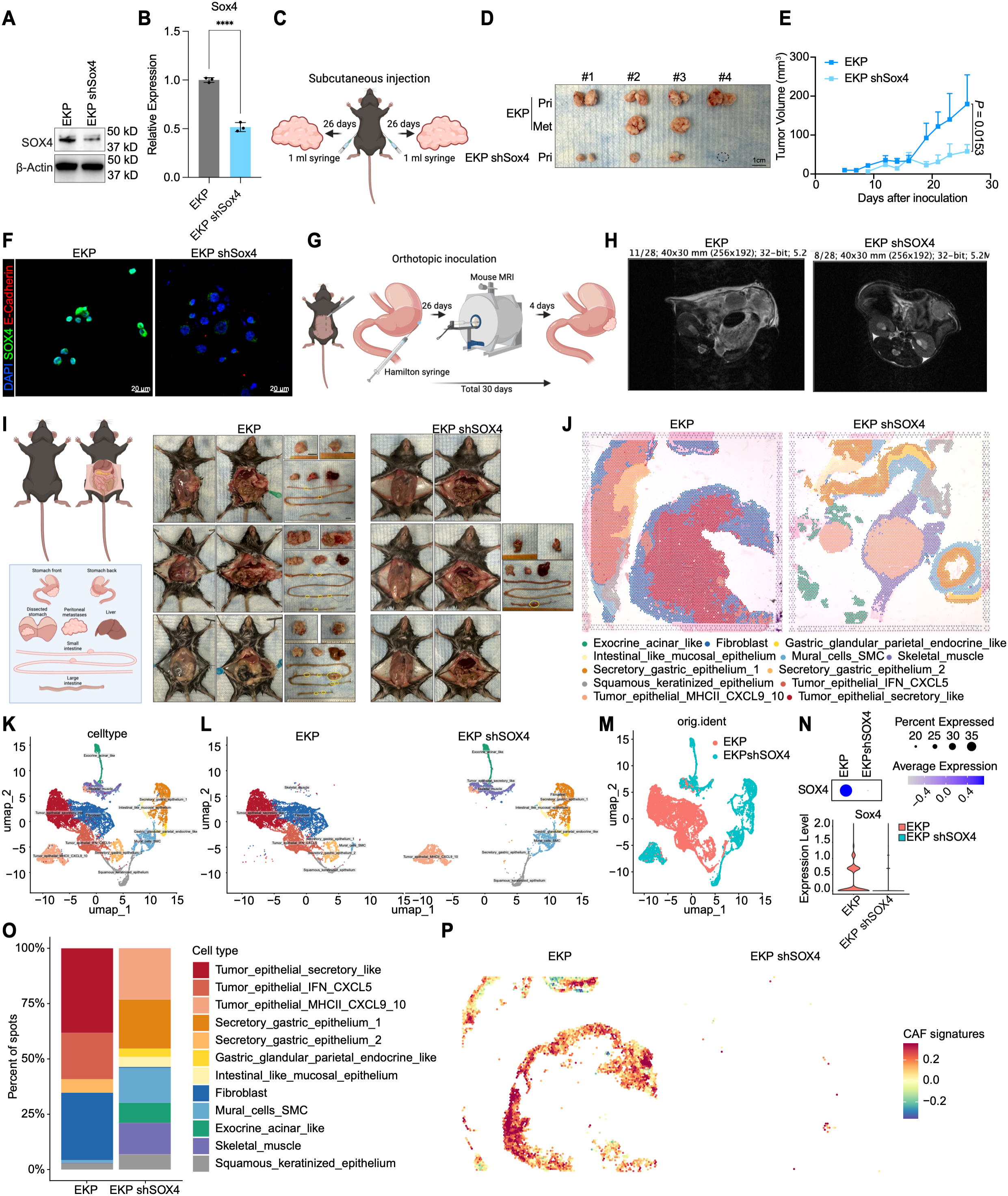
Sox4 loss remodels the spatial tumor microenvironment in immunocompetent gastric tumors. **(A–B)** Western blot (**A**) and quantitative PCR (**B**) validation of *Sox4* knockdown in *CDH1* knockout; *Kras*^G12D^/+; *Trp53* knockout (EKP) murine gastric cancer cells. **(C)** Schematic illustration of the subcutaneous tumor transplantation experiment using EKP and EKP sh*Sox4* cells. **(D)** Representative images of primary and metastatic tumors collected from mice bearing EKP or EKP sh*Sox4* tumors. **(E)** Tumor growth curves of subcutaneous tumors derived from EKP and EKP sh*Sox4* cells. **(F)** Representative immunofluorescence images showing SOX4 and E-cadherin expression in EKP and EKP sh*Sox4* cells. **(G)** Experimental design of the orthotopic gastric cancer model established using EKP and EKP sh*Sox4* cells in C57BL/6 mice. **(H)** Representative magnetic resonance imaging (MRI) images obtained 26 days after orthotopic implantation. **(I)** Representative gross images of primary gastric tumors and metastatic lesions involving the peritoneum, liver, small intestine, and large intestine. **(J)** Spatial clustering of Visium spatial transcriptomic profiles from primary tumors and peritoneal metastatic lesions derived from EKP and EKP sh*Sox4* tumors. **(K–M)** UMAP visualization of annotated cellular populations (**K**), distribution of cells by experimental group (**L**), and sample identity (**M**). **(N)** Spatial expression of *Sox4* and violin plot showing *Sox4* expression levels in EKP and EKP sh*Sox4* tumors. **(O)** Relative abundance of annotated cellular populations in EKP and EKP sh*Sox4* tumors. **(P)** Spatial distribution of CAF signature scores in EKP and EKP sh*Sox4* tumors. Data are presented as mean ± SD. \**P* < 0.05; \*\**P* < 0.01; \*\*\**P* < 0.001; \*\*\*\**P* < 0.0001.

To determine the impact of *Sox4* depletion on tumor progression in a physiologically relevant setting, we established an orthotopic gastric cancer model in immunocompetent mice (**Fig. 5G**)^24^. Tumor growth was monitored by magnetic resonance imaging (MRI) on day 26 after implantation (**Fig. 5H**), followed by tissue collection four days later. Gross examination revealed primary gastric tumors together with metastatic tumors involving the peritoneum, liver, small intestine, and large intestine (**Fig. 5I**), allowing assessment of tumor dissemination in the presence of a functional immune system.

To characterize the spatial organization of the tumor microenvironment, primary tumors and metastatic tumors were embedded on the same tissue section and subjected to histopathological evaluation prior to spatial transcriptomic analysis (**Supplementary Fig. S7A**). Visium spatial transcriptomic profiling identified distinct spatial architectures between control and *Sox4*-knockdown tumors (**Fig. 5J**). Unsupervised clustering revealed substantial remodeling of tissue composition following *Sox4* depletion, which was further supported by UMAP visualization and cell-type annotation (**Figs. 5K–M**).

As expected, *Sox4* expression was markedly reduced in the *Sox4*-knockdown tumors (**Fig. 5N**). Analysis of cellular composition demonstrated a profound reduction in fibroblast abundance following *Sox4* depletion (**Fig. 5O**). Importantly, spatial mapping of CAF-associated transcriptional programs revealed a marked decrease in CAF signature scores throughout *Sox4*-knockdown tumors compared with control tumors (**Fig. 5P**)^30^.

Collectively, these findings demonstrate that *Sox4* depletion suppresses tumor growth and reshapes the spatial tumor microenvironment in immunocompetent gastric cancer models. The reduction in fibroblast abundance and CAF-associated programs provides in vivo evidence that Sox4 contributes to the establishment and maintenance of a CAF-enriched tumor microenvironment.

### SOX4 promotes fibroblast activation through the PRSS3–F2R signaling axis

To identify signaling pathways that mediate epithelial–fibroblast communication in *SOX4*-high tumors, we interrogated ligand–receptor interactions using the GSE150290 single-cell RNA-sequencing dataset^28^. CellChat analysis revealed that the PRSS3–F2R ligand–receptor pair was selectively enriched in epithelial-to-fibroblast signaling and was predominantly observed in *SOX4*-high tumors (**Fig. 6A**). Consistent with this observation, both PRSS3 and F2R were significantly upregulated in *SOX4*-high tumors within the GSE150290 cohort (**Fig. 6B**). Analysis of the TCGA-STAD dataset further confirmed elevated expression of *PRSS3* and F2R in gastric cancers compared with normal gastric tissues (**Fig. 6C**), supporting the clinical relevance of this signaling axis.

**Figure 6.**
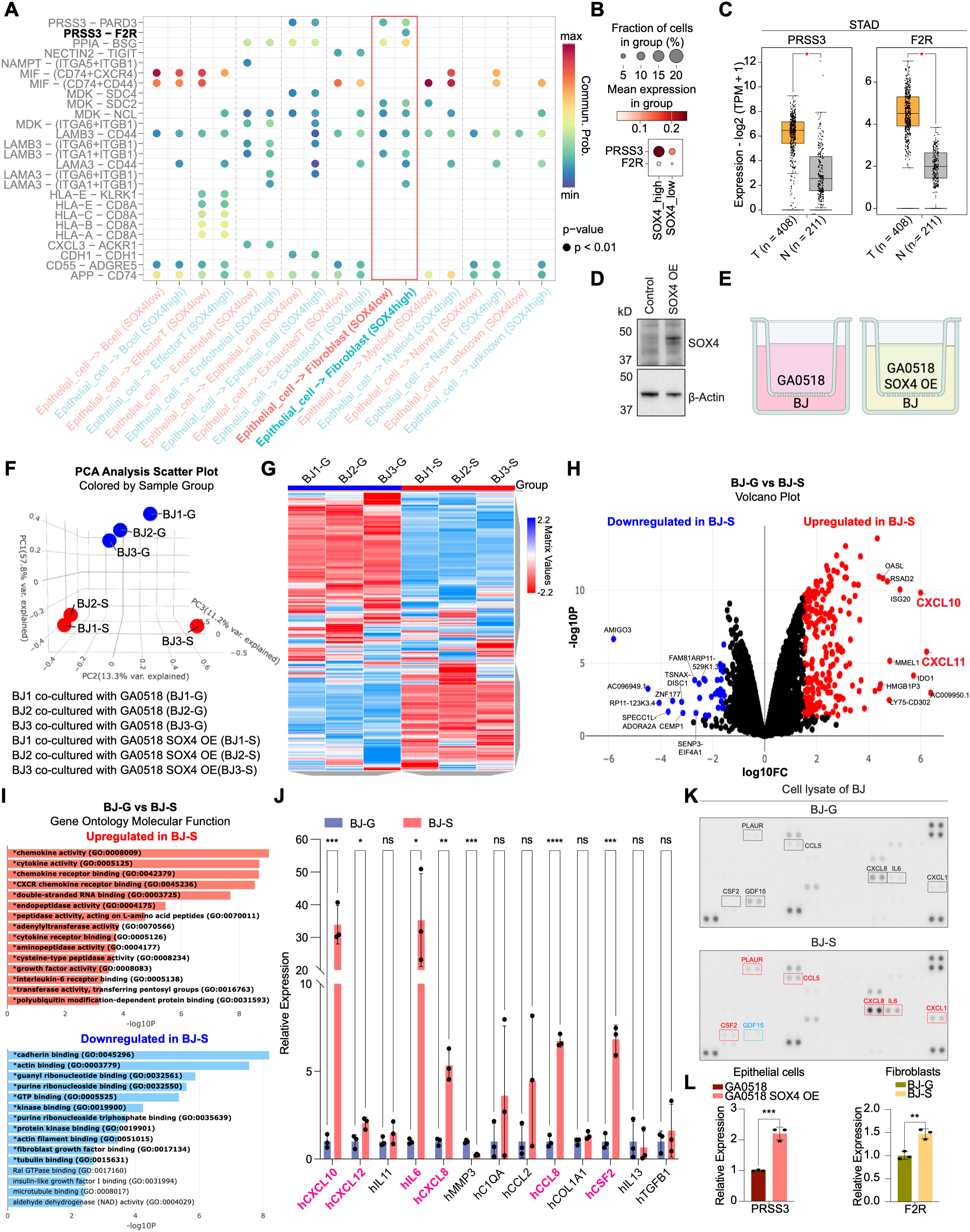
SOX4 promotes fibroblast activation through the PRSS3–F2R signaling axis. **(A)** CellChat ligand–receptor analysis of the GSE150290 cohort identifying PRSS3–F2R signaling as a preferential epithelial-to-fibroblast interaction enriched in *SOX4*-high tumors. **(B)** Expression levels of *PRSS3* and *F2R* in *SOX4*-high and *SOX4*-low tumors from GSE150290. **(C)** Expression of *PRSS3* and *F2R* in gastric tumors and normal gastric tissues from the TCGA-STAD cohort. **(D)** Western blot validation of SOX4 overexpression in GA0518 gastric cancer cells. **(E)** Schematic illustration of the transwell co-culture system. GA0518 control or *SOX4*-overexpressing cells were cultured in the upper chamber, while BJ fibroblasts were cultured in the lower chamber and collected after 72 hours for downstream analyses. **(F)** Principal component analysis of RNA-sequencing profiles from BJ fibroblasts. BJ-G denotes BJ fibroblasts co-cultured with GA0518 cells, whereas BJ-S denotes BJ fibroblasts co-cultured with GA0518 *SOX4*-overexpressing cells. **(G)** Heatmap showing differentially expressed genes between BJ-G and BJ-S fibroblasts. **(H)** Volcano plot showing differentially expressed genes between BJ-G and BJ-S fibroblasts. **(I)** Gene ontology analysis of differentially expressed genes in BJ-S fibroblasts. **(J)** Expression of CAF-associated genes in BJ-G and BJ-S fibroblasts. **(K)** Cytokine array analysis of conditioned media collected from BJ-G and BJ-S fibroblasts. **(L)** Quantitative PCR validation of *PRSS3* expression in GA0518 cells and *F2R* expression in BJ fibroblasts following co-culture. Data are presented as mean ± SD. \**P* < 0.05; \*\**P* < 0.01; \*\*\**P* < 0.001; \*\*\*\**P* < 0.0001.

Because PRSS3 encodes a secreted serine protease and F2R (PAR1) functions as a cell-surface receptor implicated in fibroblast activation^31,32^, we hypothesized that *SOX4*-high gastric cancer cells may promote fibroblast activation through paracrine PRSS3–F2R signaling. To test this hypothesis, *SOX4* overexpression was first validated in GA0518 gastric cancer cells by western blot analysis (**Fig. 6D**). We then established an indirect Transwell co-culture system in which GA0518 control or *SOX4*-overexpressing cells were cultured in the upper chamber and BJ fibroblasts were cultured in the lower chamber (**Fig. 6E**). BJ cells are normal neonatal foreskin fibroblasts rather than CAFs, allowing evaluation of whether tumor-derived factors can induce CAF-like phenotypes^33^. For subsequent analyses, BJ fibroblasts co-cultured with control GA0518 cells were designated BJ-G, whereas BJ fibroblasts co-cultured with SOX4-overexpressing GA0518 cells were designated BJ-S.

Following 72 hours of indirect co-culture, BJ-S fibroblasts exhibited noticeable morphological changes compared with BJ or BJ-G cells. Specifically, BJ-S fibroblasts displayed a less organized and irregular morphology, losing the characteristic aligned spindle-like appearance typically observed in normal fibroblasts (**Supplementary Fig. S8A**). These observations suggested that soluble factors released by *SOX4*-high gastric cancer cells induced phenotypic alterations in adjacent fibroblasts. BJ-G and BJ-S fibroblasts were subsequently isolated for RNA sequencing.

Principal component analysis demonstrated clear transcriptional separation between BJ-G and BJ-S samples (**Fig. 6F**). Consistently, unsupervised clustering revealed widespread transcriptional reprogramming in BJ-S fibroblasts (**Fig. 6G**). Differential expression analysis identified substantial upregulation of inflammatory mediators, including CXCL10 and CXCL11 in BJ-S fibroblasts (**Fig. 6H**).

Gene ontology analysis further demonstrated enrichment of pathways associated with cytokine activity, chemokine signaling, receptor–ligand interactions, and inflammatory responses in BJ-S fibroblasts (**Fig. 6I**). In contrast, pathways related to cell adhesion and cell–cell junction organization were reduced, suggesting acquisition of a more activated and migratory phenotype^34^. Consistent with CAF activation, multiple CAF-associated genes, including *CXCL10, CXCL12, IL6, CXCL8, CCL8,* and *CSF2*, were significantly increased in BJ-S fibroblasts (**Fig. 6J**)^30^.

To determine whether these transcriptional changes were accompanied by altered cytokine secretion, conditioned media from BJ-G and BJ-S fibroblasts were analyzed using a cytokine array. Increased secretion of multiple inflammatory mediators, including IL6 and CXCL8, was observed in BJ-S fibroblasts (**Fig. 6K**), supporting activation of a pro-inflammatory CAF-like phenotype^35,36^.

Finally, quantitative PCR confirmed increased *PRSS3* expression in SOX4-overexpressing GA0518 cells and increased *F2R* expression in BJ-S fibroblasts (**Fig. 6L**). Together, these findings identify the PRSS3–F2R signaling axis as a potential mechanism by which *SOX4*-high gastric cancer cells promote fibroblast activation and establish a CAF-enriched tumor microenvironment.

### SOX4 cooperates with the YAP1–TEAD1 complex to activate the PRSS3–F2R signaling axis

To investigate the mechanism by which SOX4 regulates *PRSS3* expression, we performed CUT&RUN analysis in GA0518 and GA0518 SOX4 OE cells. Increased SOX4 occupancy was observed at the *PRSS3* locus following SOX4 overexpression and was accompanied by enrichment of the active chromatin marks H3K4Me3 and H3K27Ac (**Fig. 7A**), suggesting transcriptional activation of PRSS3. Consistent with these findings, ATAC-seq analysis demonstrated widespread chromatin remodeling in GA0518 SOX4 OE cells (**Fig. 7B**), with global accessibility profiles further summarized in **Supplementary Figs. S9A–B**.

**Figure 7.**
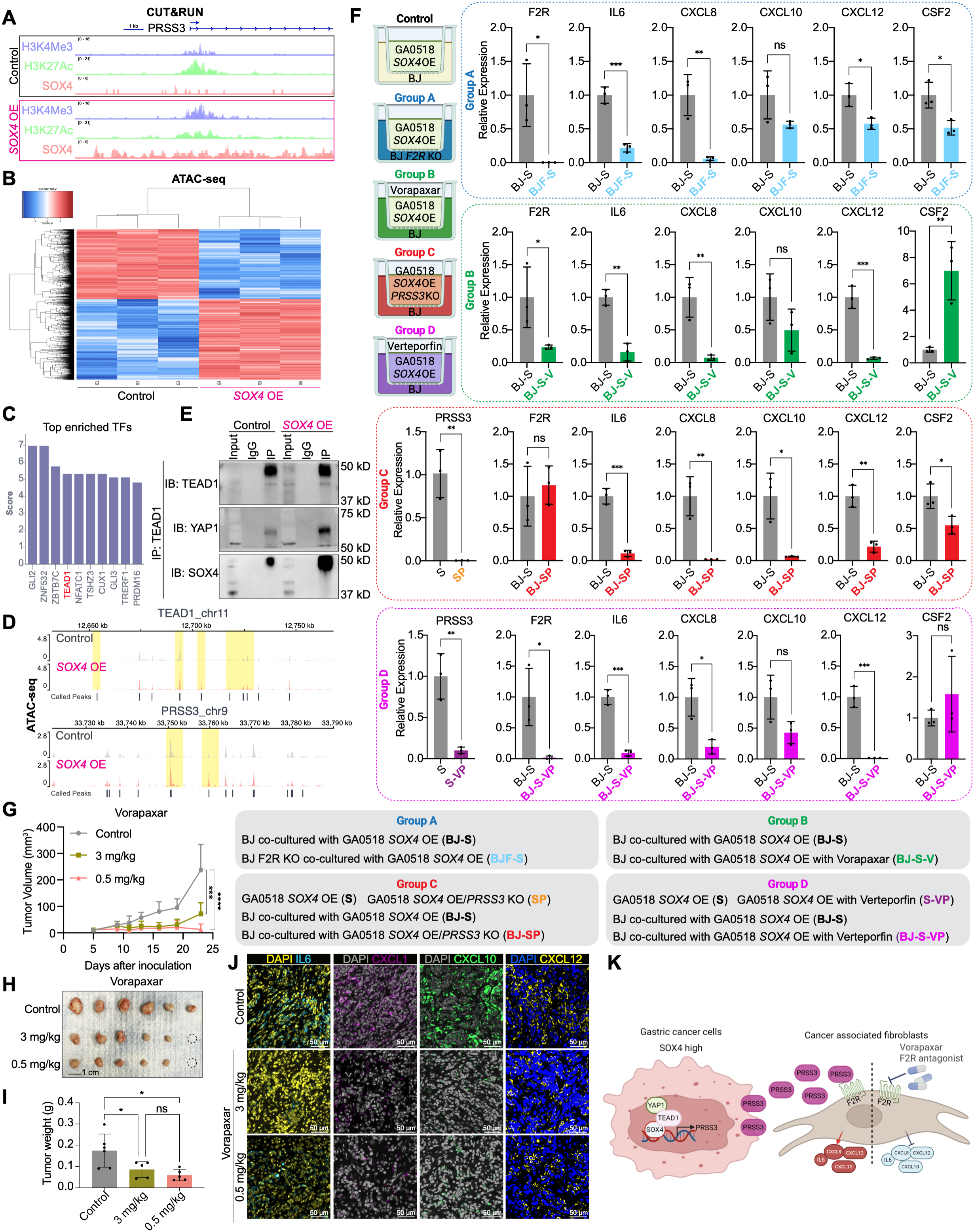
SOX4 cooperates with the YAP1–TEAD1 complex to activate the PRSS3–F2R signaling axis. **(A)** CUT&RUN analysis showing SOX4 occupancy and enrichment of H3K4Me3 and H3K27Ac at the *PRSS3* locus in GA0518 and GA0518 *SOX4* OE cells. **(B)** ATAC-seq heatmap showing differential chromatin accessibility between GA0518 and GA0518 *SOX4* OE cells. **(C)** Transcription factor enrichment analysis identifying candidate regulators whose target gene sets are over-represented among genes associated with chromatin regions altered by *SOX4* overexpression. **(D)** ATAC-seq tracks demonstrating increased chromatin accessibility at the TEAD1 and *PRSS3* loci in GA0518 SOX4 OE cells. **(E)** Co-immunoprecipitation analysis showing interactions among SOX4, TEAD1, and YAP1. **(F)** Functional validation of the YAP1–TEAD1–PRSS3–F2R signaling axis using genetic and pharmacologic perturbations. Group A: BJ-S versus BJF-S (*F2R* knockout fibroblasts). Group B: BJ-S versus BJ-S-V (Vorapaxar-treated fibroblasts). Group C: BJ-S versus BJ-SP (*PRSS3* knockout GA0518 SOX4 OE cells). Group D: BJ-S versus BJ-S-VP (Verteporfin-treated GA0518 SOX4 OE cells). Expression levels of PRSS3, F2R, and CAF-associated genes were determined by quantitative PCR. **(G)** Tumor growth curves of mice treated with vehicle control or Vorapaxar. **(H)** Representative images of tumors collected from vehicle- and Vorapaxar-treated mice. **(I)** Quantification of tumor weight at endpoint. **(J)** Representative immunofluorescence images of IL6 (cyan), CXCL1 (magenta), CXCL10 (green), and CXCL12 (yellow) in tumor tissues from mice treated with vehicle (Control) or vorapaxar at 3 mg/kg or 0.5 mg/kg. Nuclei were counterstained with DAPI. Scale bars, 50 μm. Because mice lack a CXCL8 orthologue, CXCL1, one of the murine CXCR2 ligands that collectively substitute for CXCL8, was assessed instead^50^. **(K)** Schematic model of SOX4 driven crosstalk between gastric cancer cells and CAFs. Data are presented as mean ± SD. Created with BioRender.com. \**P* < 0.05; \*\**P* < 0.01; \*\*\**P* < 0.001; \*\*\*\**P* < 0.0001.

To identify transcriptional regulators potentially cooperating with SOX4, transcription factor enrichment analysis was performed on genes associated with differentially accessible chromatin regions. Among the top-ranked candidate transcription factors, TEAD1 was significantly enriched (**Fig. 7C**). To prioritize candidates for further investigation, we examined the relationship between SOX4 and the top enriched transcription factors identified by this analysis. TEAD1 showed a significant positive correlation with SOX4 (**Supplementary Fig. S9C**). TEAD1 was of particular interest because TEAD family transcription factors are well-established downstream effectors of the Hippo pathway^37^. A point of contact between SOX factors and this pathway has been reported, in that SOX9 binds YAP directly through the HMG domain shared by SOX4 ^38^. Although YAP1 was not identified among the top enriched factors, it is a well-known transcriptional co-activator that lacks direct DNA-binding activity and commonly functions through interaction with TEAD proteins^39^. Based on this biological context, we hypothesized that SOX4 might cooperate with a TEAD1-containing transcriptional complex and therefore included YAP1 in subsequent analyses. Examination of chromatin accessibility tracks demonstrated increased accessibility at both the *TEAD1* and *PRSS3* loci in GA0518 SOX4 OE cells (**Fig. 7D**). To test whether SOX4 forms part of this transcriptional regulatory machinery, we next examined potential interactions between SOX4 and the TEAD1–YAP1 complex. Co-immunoprecipitation experiments confirmed associations among SOX4, TEAD1, and YAP1 (**Fig. 7E**), suggesting a model in which SOX4 cooperates with the YAP1–TEAD1 transcriptional complex to promote *PRSS3* expression.

To determine whether the PRSS3–F2R signaling axis is functionally required for fibroblast activation, we utilized the transwell co-culture system shown in **Figure 6** and performed a series of genetic and pharmacologic perturbation experiments (**Fig. 7F**). Disruption of F2R in fibroblasts (Group A; BJF-S) markedly reduced the expression of multiple CAF-associated genes, including *IL6, CXCL8, CXCL12,* and *CSF2,* compared with BJ-S fibroblasts. Similarly, treatment with the FDA approved PAR1 (F2R) antagonist Vorapaxar (Group B; BJ-S-V) significantly suppressed CAF-associated gene expression^40,41^. Genetic deletion of *PRSS3* in GA0518 SOX4 OE cells (Group C; BJ-SP) also reduced expression of CAF-associated inflammatory mediators in co-cultured fibroblasts. Furthermore, inhibition of YAP1–TEAD signaling using Verteporfin (Group D; BJ-S-VP) produced comparable effects, leading to suppression of *PRSS3* expression in GA0518 SOX4 OE cells and attenuation of CAF-associated gene expression in fibroblasts^42^. Collectively, these findings support that *SOX4*-driven fibroblast activation depends on an intact YAP1–TEAD1–PRSS3–F2R signaling cascade.

To evaluate the therapeutic potential of targeting this pathway, mice bearing SOX4-high tumors were treated with vorapaxar. Vorapaxar treatment significantly suppressed tumor growth in vivo (**Fig. 7G**), resulting in reduced tumor size (**Fig. 7H**) and tumor weight (**Fig. 7I**) at endpoint. Statistical analyses at individual time points demonstrated that tumor growth inhibition became evident beginning on day 11 in the 0.5 mg/kg treatment group and day 13 in the 3 mg/kg treatment group, with sustained suppression observed thereafter (**Supplementary Fig. S9D**). These findings indicate that pharmacologic inhibition of F2R progressively impairs tumor progression. Consistent with suppression of CAF-associated signaling, immunofluorescence analyses of tumor tissues revealed reduced expression of inflammatory and CAF-associated markers following Vorapaxar treatment (**Fig. 7J and Supplementary Fig. S10**). Together, these data establish a mechanistic model in which SOX4 cooperates with the YAP1–TEAD1 complex to activate *PRSS3* transcription, thereby driving F2R-dependent fibroblast remodeling and tumor progression (**Fig. 7K**). By identifying the PRSS3–F2R axis as a druggable proteinase–GPCR signaling circuit, our findings provide a rationale for therapeutically disrupting tumor–CAF communication, rather than targeting tumor cells alone, in *SOX4*-high gastric cancer.

## DISCUSSION

In this study, we identify SOX4 as a regulator of epithelial–fibroblast communication in gastric cancer. Although SOX4 has been implicated in tumor cell-intrinsic programs, including proliferation, stemness, EMT, and metastases^10–12^, our findings reveal an additional role for SOX4 in tumor microenvironment remodeling. SOX4 expression was elevated in gastric cancer and associated with aggressive clinicopathologic features and poor clinical outcomes (**Fig. 1**). Functional perturbation further showed that SOX4 gain and loss altered tumor progression in vivo (**Figs. 2 and 3**). Together with our observations from single-cell and spatial transcriptomic analyses, these findings suggest that SOX4 may promote gastric cancer progression not only through tumor cell-intrinsic mechanisms but also through modulation of the tumor microenvironment. A central finding of this work is that SOX4 is linked to a CAF-enriched tumor microenvironment. Single-cell analyses across independent cohorts showed that SOX4-high tumors were associated with increased CAF signatures and enhanced epithelial–fibroblast communication (**Fig. 4**). Spatial transcriptomic analysis in an immunocompetent gastric cancer model further demonstrated that *Sox4* depletion reduced fibroblast abundance and CAF-associated programs in vivo (**Fig. 5**). Together, these findings suggest that SOX4 contributes to the establishment and maintenance of a fibroblast-supportive niche.

What our data do not establish is which CAF state SOX4 promotes. Signatures for iCAFs, myCAFs and apCAFs were all enriched in SOX4-high tumors (**Supplementary Fig. S6E**), whereas co-culture induced a predominantly inflammatory, iCAF-like secretory program (**Fig. 6**). The two readouts differ in setting, one in patient tumors where matrix contact and TGF-β are present and one in a transwell system driven by soluble factors alone, and may therefore reflect a fibroblast compartment that is broadly activated rather than polarized toward a single state^35^. Subtype-resolved profiling of fibroblasts from SOX4-high and SOX4-low tumors, combined with lineage tracing and selective perturbation such as fibroblast-restricted *F2R* deletion, would determine whether SOX4 preferentially promotes a specific CAF state and whether the PRSS3–F2R axis acts specifically on the inflammatory program.

Mechanistically, our study identifies PRSS3–F2R signaling as a potential mediator of *SOX4*-driven epithelial–fibroblast communication. Ligand–receptor analysis suggested that PRSS3–F2R signaling was enriched in epithelial-to-fibroblast communication in *SOX4*-high tumors, and co-culture experiments demonstrated that *SOX4*-overexpressing GA0518 cells induced CAF-like transcriptional and secretory programs in BJ fibroblasts (**Fig. 6**). These findings support a model in which SOX4-high tumor cells communicate with fibroblasts through soluble factors in the absence of direct cell contact, consistent with paracrine fibroblast activation described in other tumor types. One limitation is that BJ fibroblasts are normal neonatal foreskin fibroblasts rather than gastric-resident fibroblasts or patient-derived CAFs. The transwell design nonetheless isolates paracrine signaling and tests whether tumor-derived signals are sufficient to induce CAF-like features, and future validation using primary gastric fibroblasts, patient-derived CAFs, or organoid–CAF co-culture systems would establish whether the same axis operates in gastric tissue.

PRSS3–F2R signaling offers a mechanism for SOX4-driven epithelial–fibroblast communication. *PRSS3* encodes mesotrypsin, which can cleave and activate protease-activated receptors^43,44^, so SOX4-high tumor cells may reach fibroblasts through a secreted protease rather than through direct contact. Placing *PRSS3* downstream of a YAP1–TEAD1 complex links a developmental transcription factor to a Hippo-associated program in stromal remodeling. How that complex is assembled is unresolved: YAP1 has no DNA-binding domain and must act through partners such as TEAD^39^, and our data do not distinguish direct recruitment of TEAD1/YAP1 to the *PRSS3* locus from an indirect chromatin mechanism. Reporter assays, ChIP-qPCR or CUT&RUN at the *PRSS3* regulatory region, and domain mapping would separate these.

The therapeutic implication of this study is that tumor progression may be suppressed by disrupting tumor–CAF communication rather than directly targeting tumor cells alone. Pharmacologic inhibition of PAR1 (F2R) with Vorapaxar reduced both tumor growth and CAF-related inflammatory markers (**Fig. 7**). This is conceptually important because PRSS3–F2R represents a proteinase–GPCR signaling axis, and GPCR-targeted therapies are generally more druggable than transcription factors such as SOX4^45,46^. While F2R signaling has been studied in coagulation, inflammation, fibrosis, and cancer^32^, our findings suggest a distinct application: repurposing F2R inhibition to interrupt tumor cell-derived protease signaling to CAFs. This shifts the therapeutic focus from directly killing tumor cells to weakening the stromal support system that sustains tumor progression. Verteporfin served here only as a tool to test whether PRSS3 induction depends on YAP1–TEAD activity. Its well-documented YAP-independent activities^47,48^, together with the requirement for YAP1–TEAD in normal tissue repair^49^, would have made any in vivo anti-tumor effect hard to attribute, so vorapaxar, which acts downstream and on the receiving cell and is approved for systemic use, was the more interpretable choice, whereas verteporfin is approved only as a light-activated photosensitizer for ocular photodynamic therapy. Whether YAP1–TEAD inhibition suppresses tumor growth through this axis in vivo remains untested.

Several questions remain. Vorapaxar may affect multiple F2R-expressing cell types, including stromal, endothelial, platelet-associated, or immune compartments. Therefore, the extent to which its anti-tumor activity is mediated specifically through CAF inhibition remains to be clarified. Cell type-specific *F2R* deletion, fibroblast-selective perturbation, or pharmacologic studies in platelet-controlled settings would help distinguish CAF-dependent from other systemic effects. In addition, although our data suggest changes in macrophage and T cell functional states following SOX4 manipulation (**Figs. 2–4**), the immune microenvironment was not comprehensively dissected. Future studies incorporating deeper immune profiling, spatial immune mapping, and combination strategies with immune checkpoint blockade may clarify how *SOX4*-driven CAF remodeling influences anti-tumor immunity. Vorapaxar is an approved antiplatelet agent whose principal clinical liability is bleeding, which will need to be weighed in any oncologic repurposing^41^. It is also likely that PRSS3–F2R is not the only pathway mediating SOX4-dependent tumor–stromal crosstalk. CellChat and transcriptomic analyses revealed broader changes in ligand–receptor interactions and inflammatory pathways (**Figs. 4 and 6**). Thus, additional epithelial–fibroblast signaling pathways may cooperate with PRSS3–F2R to establish a CAF-rich microenvironment. Defining these parallel pathways may be important for designing combination approaches, particularly because CAF biology is heterogeneous and context-dependent.

In summary, our findings support a model in which SOX4 promotes gastric cancer progression by fibroblast remodeling. SOX4 cooperates with YAP1–TEAD1 to activate *PRSS3* expression in tumor cells, which in turn engages F2R-dependent signaling in fibroblasts to promote CAF-like activation and tumor-supportive inflammation. By identifying a druggable proteinase–GPCR axis that mediates tumor–CAF crosstalk, this study provides a potential therapeutic strategy for *SOX4*-high gastric cancer focused on disrupting the stromal support network rather than targeting tumor cells alone.

## SUPPLEMENTARY TABLES

Supplementary Table 1. Cancer-associated fibroblast signature gene sets

Supplementary Table 2. Antibodies and detection reagents used in this study

Supplementary Table 3. Plasmids and lentiviral vectors used in this study

Supplementary Table 4. Guide RNA and shRNA target sequences

Supplementary Table 5. Primer sequences used for quantitative real-time PCR

Supplementary Table 6. Marker genes for each cluster in the GSE150290 gastric cancer single cell RNA sequencing dataset

Supplementary Table 7. Cluster annotation and top marker genes for the mouse Visium spatial transcriptomic data

Supplementary Table 8. Transcription factor enrichment analysis of differentially accessible chromatin regions

Supplementary Table 9. Cluster identities for the GSE150290 gastric cancer single cell RNA sequencing dataset

Supplementary Table 10. Software, algorithms and public resources

## DATA AVAILABILITY

The sequencing data generated in this study have been deposited in the Gene Expression Omnibus (GEO). Bulk RNA sequencing of co-cultured BJ fibroblasts, accession GSE354881.

ATAC sequencing of GA0518 cells, accession GSE354887. CUT&RUN of GA0518 cells, accession GSE354886.

Visium spatial transcriptomics of mouse orthotopic tumors, accession GSE354969.

Previously published datasets reanalyzed in this study are available under GEO accessions GSE150290, GSE183904 and GSE239676, European Genome-Phenome Archive accession EGAS00001004443, and The Cancer Genome Atlas Stomach Adenocarcinoma cohort. All other data supporting the findings of this study are available within the article and its supplementary information.

## MATERIALS AND METHODS

### Human Gastric Cancer Cohorts

Primary gastric adenocarcinoma specimens were obtained from patients who underwent surgical resection at the University of Texas MD Anderson Cancer Center under protocols approved by the Institutional Review Board (IRB). Formalin-fixed, paraffin-embedded (FFPE) tumor tissues and matched clinicopathologic information were retrieved from the institutional tissue repository. Clinical variables, including age, sex, Lauren classification, tumor stage, lymph node status, recurrence status, treatment history, and survival outcomes, were collected from electronic medical records and institutional databases.

A tissue microarray (TMA) cohort consisting of 261 gastric cancer cases was initially assembled. Cases with inadequate tissue, uninterpretable staining, missing clinicopathologic information, or insufficient follow-up data were excluded from subsequent analyses. A total of 228 evaluable cases were included in the final study cohort. Tumors were classified according to the Lauren classification system, and were categorized as intestinal-type, diffuse-type, or mixed-type gastric adenocarcinoma.

Overall survival (OS) was defined as the interval between diagnosis and death from any cause or last follow-up. Recurrence-free survival (RFS) was defined as the interval between surgical resection and documented disease recurrence or last follow-up.

For independent validation, publicly available gastric cancer datasets were analyzed. Bulk RNA-sequencing data, clinicopathologic information, and survival data from The Cancer Genome Atlas Stomach Adenocarcinoma (TCGA-STAD) cohort were downloaded and processed using R software. Additional transcriptomic and single-cell datasets were obtained from the Gene Expression Omnibus (GEO) database and analyzed as described below.

### Tissue Microarray Construction

Tissue microarrays were generated from archived FFPE gastric cancer specimens. Hematoxylin and eosin (H&E)-stained sections from each case were reviewed by an experienced gastrointestinal pathologist to identify representative tumor regions. Corresponding donor blocks were selected, and tissue cores were transferred into recipient paraffin blocks using a tissue microarrayer according to standard procedures.

To minimize sampling bias and account for intratumoral heterogeneity, multiple representative tumor cores were obtained from each case whenever possible. Serial 4-μm sections were cut from completed TMA blocks and used for immunohistochemical analyses.

### Immunohistochemistry and Immunofluorescence Staining

FFPE tissue sections were deparaffinized in xylene and rehydrated through graded ethanol solutions. Antigen retrieval was performed using citrate-based Antigen Unmasking Solution (BioGenex Laboratories).

Endogenous peroxidase activity was blocked with hydrogen peroxide, followed by incubation with blocking buffer to reduce nonspecific staining.

For immunohistochemistry (IHC), sections were incubated with primary antibodies overnight at 4°C, followed by biotinylated species-specific secondary antibodies and the VECTASTAIN Elite ABC-HRP Kit (Vector Laboratories, cat. no. PK-6100). Signal detection was performed using the DAB Substrate Kit (Vector Laboratories, cat. no. SK-4100), and slides were counterstained with Mayer’s hematoxylin (Agilent, cat. no. S330930-2).

For immunofluorescence (IF), sections were incubated overnight at 4°C with primary antibodies against SOX4, Ki-67, E-cadherin, α-SMA, CD8α, F4/80, CD206, IL6, CXCL1, CXCL10, or CXCL12, followed by Alexa Fluor-conjugated species-specific secondary antibodies and counterstaining with DAPI. All primary and secondary antibody details, including vendors, catalogue numbers, clones, and dilutions, are listed in **Supplementary Table 2**.

### Evaluation of Staining and Clinicopathological Correlation Analysis

SOX4 expression was independently evaluated by two investigators blinded to clinical outcomes. Nuclear staining intensity and the percentage of positive tumor cells were assessed and combined into an H-score. Staining intensity was graded as 0 (negative), 1 (weak), 2 (moderate), or 3 (strong). H-scores were calculated using the formula:

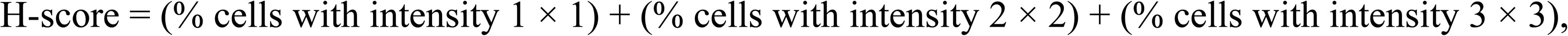

yielding a total score ranging from 0 to 300.

Patients in the institutional cohort were stratified into SOX4-high and SOX4-low groups at the median H-score, and patients in the TCGA-STAD cohort at a cutoff of 12.10 determined by receiver operating characteristic analysis against overall survival.

Associations between tumoral SOX4 H-scores and clinicopathologic characteristics were assessed by unpaired two-tailed Student’s t-test for two group comparisons and one-way ANOVA with post hoc multiple comparison testing for comparisons across more than two groups. Proportions were compared using the Fisher exact test.

Survival curves were estimated by the Kaplan–Meier method and compared by the log-rank test, with Holm correction applied to post hoc pairwise comparisons. Univariable and multivariable Cox proportional hazards models were used to estimate hazard ratios with 95% confidence intervals, with age, sex, race, TNM stage, histologic type, tumor grade, chemoradiation therapy and tumoral SOX4 positivity included in the multivariable models. All tests were two sided and *P* < 0.05 was considered statistically significant. All analyses were performed using GraphPad Prism 11.0.2.

Immunofluorescence images were quantified using ImageJ and are expressed as the percentage of marker positive cells among DAPI positive nuclei or as the number of positive cells per high power field.

### Cell Lines and Cell Culture

The human gastric cancer cell lines GA0518 and GA0804 were established from malignant ascites collected from patients with advanced gastric adenocarcinoma and have been previously described^20^. These patient-derived cell lines retain molecular and phenotypic characteristics of diffuse and metastatic gastric cancer. BJ fibroblasts, an immortalized human fibroblast cell line derived from normal foreskin tissue, were obtained from ATCC.

The murine gastric cancer cell line EKP was derived from gastric tumors arising in genetically engineered mouse models harboring *Kras* activation, *Trp53* loss, and *Cdh1* deletion. EKP cells were used for immunocompetent mouse studies and orthotopic implantation experiments.

Gastric cancer cell lines were cultured in RPMI-1640 (Corning, cat. no. MT10040CV) and BJ fibroblasts in Dulbecco’s Modified Eagle Medium (DMEM; Cytiva HyClone, cat. no. SH30243.01), each supplemented with 10% fetal bovine serum (FBS; GenDEPOT, cat. no. F0900-050) and 1% penicillin and streptomycin. Cells were maintained at 37°C in a humidified incubator containing 5% CO₂.

### Generation of Stable SOX4 Overexpression and Knockdown Cell Lines

Lentiviral particles were produced in HEK293T packaging cells by co-transfection with pCMV.DR8.2 and pCMV.VSV.G. SOX4 expression was induced with 1 μg/mL doxycycline hyclate (Sigma-Aldrich, cat. no. D9891) for 24 hours.

For *SOX4* knockdown studies, short hairpin RNAs (shRNAs) targeting SOX4 were cloned into lentiviral vectors and introduced into gastric cancer cells using similar procedures. Stable knockdown cells were selected using antibiotic resistance and validated by quantitative real-time PCR and western blot analysis.

Control cell lines were generated using empty vectors or non-targeting shRNA constructs and maintained under identical culture conditions. Plasmids are listed in **Supplementary Table 3**.

### CRISPR/Cas9-Mediated Gene Knockout

CRISPR/Cas9-mediated gene editing was used to generate *PRSS3*-deficient gastric cancer cells and *F2R*-deficient fibroblasts. Single-guide RNAs (sgRNAs) targeting human PRSS3 and F2R were obtained as pre-designed all-in-one sgRNA and Cas9 expression clones (GeneCopoeia) and were not cloned in house. Guide sequences and clone identifiers are listed in **Supplementary Table 4**.

For *SOX4* knockout, sgRNAs were cloned into the lentiviral vector pLentiCrispr-V2-mOrange using BsmBI, lentivirus was produced in HEK293T cells, and transduced cells were enriched by mOrange fluorescence-based sorting and puromycin before single-cell cloning. Knockout clones were validated by immunoblot against blank-vector controls. For PRSS3 and F2R, all-in-one sgRNA and Cas9 expression clones were introduced by transient transfection without lentiviral packaging, and edited cells were enriched by sorting on the vector-encoded fluorescent reporter; these are therefore edited cell pools rather than clonal knockout lines, and knockout efficiency was assessed at the protein level. All plasmids and lentiviral vectors are listed in

**Supplementary Table 3**, and all guide RNA and shRNA target sequences are listed in **Supplementary Table 4**.

### Drug Treatments

Verteporfin (MedChemExpress, cat. no. HY-B0146), a disruptor of YAP1–TEAD interactions, was used to inhibit YAP-dependent transcriptional activity. Vorapaxar (MedChemExpress, cat. no. HY-10119), a selective antagonist of protease-activated receptor-1 (PAR1 [F2R]), was used to inhibit PRSS3-F2R signaling. Stock solutions were prepared according to the manufacturers’ recommendations and diluted in culture medium immediately prior to use.

For in vitro studies, cells were treated with 1 μM Vorapaxar for 72 h, with 1 μM Verteporfin for 24 h, or with vehicle control, before RNA extraction, protein analysis, or co-culture experiments. Verteporfin was used without photoactivation and all procedures involving it were performed under subdued light. For in vivo studies, mice were randomized into treatment groups and administered Vorapaxar or vehicle according to the experimental design. Detailed treatment schedules and dosages are provided in the corresponding figure legends.

### Cell Proliferation Assay

Cell proliferation was monitored by live cell imaging using an IncuCyte S3 system (Sartorius). Cells were seeded into 96-well plates at equal densities and phase contrast images were acquired at 12 hours. Cell confluency was calculated as the percentage of the imaging field occupied by cells, and proliferation curves were generated from triplicate wells.

### Colony Formation Assay

Cells were seeded at low density in six-well plates and cultured for approximately 10–14 days until visible colonies formed. Colonies were fixed with paraformaldehyde and stained with crystal violet (Sigma-Aldrich, cat. no. C0775). Plates were imaged, and colonies containing more than 50 cells were counted in ImageJ software.

### Tumor Sphere Formation Assay

Cells were cultured under serum-free conditions in ultra-low attachment plates in serum-free Dulbecco’s Modified Eagle Medium/F-12 supplemented with 20 ng/mL epidermal growth factor, 5 μg/mL insulin, 0.5 μg/mL hydrocortisone, 2% B27 supplement without vitamin A, and 1% N2 supplement. Cells were maintained for 7-14 days, and tumor spheres were imaged using phase-contrast microscopy. Sphere number and sphere diameter were quantified using ImageJ software.

### RNA Isolation and Quantitative Real-Time PCR

Total RNA was extracted using TRIzol Reagent (Invitrogen, cat. no. 15596026) according to the manufacturer’s instructions. RNA concentration and purity were determined spectrophotometrically. Complementary DNA (cDNA) was synthesized using the iScript Reverse Transcription Supermix (Bio-Rad, cat. no. 1708841).

Quantitative real-time PCR was performed with iQ SYBR Green Supermix (Bio-Rad, cat. no. 1708882) on a Bio-Rad CFX96 Real-Time PCR Detection System, and relative expression was calculated by the 2^-ΔΔCt method with *GAPDH* as the reference gene.

Primer sequences are listed in **Supplementary Table 5**.

### Western Blot Analysis

Cells were lysed in RIPA buffer supplemented with protease and phosphatase inhibitors. Protein concentrations were determined using the Pierce BCA Protein Assay Kit (Thermo Scientific, cat. no. 23225). Equal amounts of protein were separated by SDS-PAGE and transferred onto NC membranes.

Membranes were blocked with 5% nonfat milk and incubated overnight at 4°C with primary antibodies. Following incubation with HRP-conjugated secondary antibodies, signals were visualized using SuperSignal West Femto Maximum Sensitivity Substrate (Thermo Scientific, cat. no. 34095) and captured using a Bio-Rad digital imaging system.

### Cytokine Array Analysis

Conditioned media were collected from BJ fibroblasts following co-culture with control or SOX4-overexpressing gastric cancer cells. Cell debris was removed by centrifugation, and supernatants were analyzed using the Proteome Profiler Human XL Cytokine Array Kit (R&D Systems, cat. no. ARY022B) according to the manufacturer’s protocol.

Membranes were incubated with conditioned media, followed by detection antibodies and chemiluminescent substrate. Signal intensity was quantified using ImageJ software and normalized to internal positive controls.

### Flow Cytometry Analysis

Single-cell suspensions were prepared from cultured cells or freshly isolated tumor tissues. Cells were incubated with Fc receptor blocking reagent (anti-mouse CD16/CD32, clone 2.4G2; BD Biosciences, cat. no. 553142, for murine samples; Human TruStain FcX, BioLegend, cat. no. 422302, for human samples) and stained with fluorophore-conjugated antibodies against the indicated cell surface markers.

Dead cells were excluded using LIVE/DEAD Fixable Aqua (Life Technologies, cat. no. L34957). For intracellular cytokine and transcription factor staining, cells were stimulated, fixed, and permeabilized using the Foxp3/Transcription Factor Staining Buffer Set (Thermo Fisher Scientific, cat. no. 00-5523-00) according to the manufacturer’s protocol. Mouse tumor-infiltrating leukocytes were stained for CD3, CD8α, IFN-γ, and FOXP3. Human peripheral blood mononuclear cells were stained for CD3, CD8, granzyme B, and IFN-γ. All flow cytometry antibodies, clones, fluorophores, and dilutions are listed in **Supplementary Table 2**.

### Aldehyde Dehydrogenase Activity Assay

Aldehyde dehydrogenase (ALDH) activity was measured using the ALDEFLUOR Kit (STEMCELL Technologies, cat. no. 01700) according to the manufacturer’s instructions. Cells were resuspended in ALDEFLUOR assay buffer containing the activated substrate BODIPY-aminoacetaldehyde and incubated 60 min at 37°C. For each sample, a parallel aliquot treated with the ALDH inhibitor diethylaminobenzaldehyde (DEAB) was processed in parallel and used to define the ALDH-negative gate. Samples were analyzed by flow cytometry, and the ALDH-positive population was quantified relative to the matched DEAB control.

### Transwell Co-culture Assays

Indirect co-culture experiments were performed in 6-well plates using Falcon permeable supports with 0.4-μm transparent PET membranes (Corning, cat. no. 353090), which permit diffusion of soluble factors while preventing direct cell–cell contact. GA0518 control or SOX4-overexpressing cells were seeded in the upper chamber, while BJ fibroblasts were cultured in the lower chamber. GA0518 cells were maintained in RPMI 1640 and BJ fibroblasts in DMEM, each supplemented with 10% fetal bovine serum. *SOX4* expression was induced with 1 μg/mL doxycycline for 24 hours before the start of co-culture, and the control vector line was treated with doxycycline in parallel.

After 72 hours of co-culture, BJ fibroblasts were collected for RNA sequencing, quantitative PCR, cytokine array analysis, and other downstream experiments. Morphological changes were documented using phase-contrast microscopy. The seeding ratio is given in the corresponding figure legends.

### Peripheral Blood Mononuclear Cell Co-culture and T Cell Phenotyping

Human peripheral blood mononuclear cells (PBMCs) were isolated by density-gradient centrifugation and co-cultured with control or SOX4-overexpressing GA0518 gastric cancer cells. After co-culture, cells were harvested and stained for the T cell surface markers CD3 and CD8, and for the intracellular markers granzyme B and IFN-γ, using the Foxp3/Transcription Factor Staining Buffer Set. The proportions of CD3-positive and CD8-positive T cells and the frequencies of granzyme B- and IFN-γ-expressing cells within the CD3-positive population were quantified by flow cytometry. Antibody details are listed in **Supplementary Table 2**.

### Animal Studies

All animal procedures were approved by the Institutional Animal Care and Use Committee (IACUC---00000232-RN05) of The University of Texas MD Anderson Cancer Center and performed in accordance with institutional guidelines. Animals were housed under specific pathogen-free conditions with free access to food and water. Mice were randomly assigned to experimental groups whenever applicable.

### Subcutaneous Tumor Models

For subcutaneous xenograft studies, gastric cancer cells were harvested during logarithmic growth, washed with phosphate-buffered saline (PBS), and resuspended in a mixture of PBS and Matrigel Matrix (Corning, cat. no. 356255). A defined number of viable cells were injected subcutaneously into the flanks of immunodeficient mice.

Tumor growth was monitored twice weekly using digital calipers. Tumor volume was calculated using the formula:

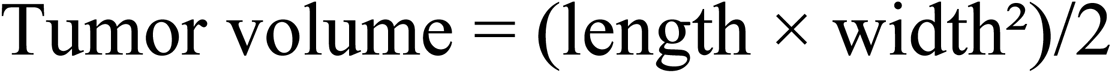

where length represents the longest tumor diameter and width represents the shortest diameter. At experimental endpoints, mice were euthanized, and tumors were excised, weighed, photographed, and processed for histologic and molecular analyses.

For therapeutic studies, mice were randomized into treatment groups once tumors became established and received vehicle or drug treatment according to the indicated experimental design.

### Orthotopic Gastric Cancer Models

Orthotopic gastric tumors were established in 4- to 5-week-old C57BL/6J mice (The Jackson Laboratory, strain no. 000664) by surgical implantation of gastric cancer cells into the gastric wall. Briefly, mice were anesthetized using inhaled isoflurane and placed on a warming pad. Following sterile preparation of the surgical field, a small upper abdominal incision was made to expose the stomach.

Tumor cells suspended in 1:1 PBS and Matrigel Matrix (Corning, cat. no. 356255) were injected into the subserosal layer of the stomach using a microsyringe. Successful implantation was confirmed by formation of a localized bleb within the gastric wall. The stomach was returned to the abdominal cavity, and the incision was closed in layers using absorbable sutures.

Animals were monitored regularly for tumor progression, body weight changes, and signs of distress. At endpoint, primary gastric tumors, metastatic lesions, and ascites were evaluated and collected for downstream analyses.

### Peritoneal Dissemination and Ascites Assessment

Peritoneal dissemination was evaluated in orthotopic tumor-bearing mice at necropsy. The abdominal cavity was systematically examined for metastatic lesions involving the peritoneum, mesentery, omentum, liver surface, diaphragm, and other intra-abdominal organs.

Ascites fluid was collected and measured when present. Omental tumor nodules and metastatic lesions were photographed, counted, and harvested for histologic analyses. Tumor burden was assessed based on primary tumor weight, metastatic lesion number, and dissemination patterns.

In selected experiments, malignant ascites-derived tumor models were established to evaluate the effects of SOX4 modulation on peritoneal tumor progression and ascites formation.

### Magnetic Resonance Imaging

Magnetic resonance imaging (MRI) was performed to monitor orthotopic tumor growth and anatomical distribution. Mice were anesthetized and imaged using a small-animal MRI system at 26 days after orthotopic implantation.

Tumor location, tumor size, and evidence of metastatic dissemination were assessed from T2-weighted images. MRI findings were subsequently confirmed by gross examination and histopathologic evaluation at necropsy.

### Tissue Collection and Histopathological Evaluation

At the study endpoint, mice were euthanized according to institutional guidelines. Primary gastric tumors, omental metastases, liver lesions, intestinal lesions, and other metastatic sites were harvested and photographed.

Tissues were fixed in 10% neutral-buffered formalin, processed, and embedded in paraffin. Serial tissue sections were stained with hematoxylin and eosin (H&E) to confirm tumor histology and metastatic involvement.

Serial sections from the same blocks were used for immunohistochemistry, immunofluorescence, and spatial transcriptomic analyses.

### Survival Studies

For survival experiments, animals were monitored until they reached predefined humane endpoints, including excessive tumor burden, severe ascites accumulation, impaired mobility, substantial weight loss, or signs of distress. The date of death or euthanasia was recorded for each animal.

Overall survival was calculated from the date of tumor implantation until death or euthanasia. Survival curves were generated using the Kaplan–Meier method and compared using the log-rank (Mantel–Cox) test.

### Single-Cell RNA Sequencing Data Processing

Single-cell RNA sequencing data from gastric cancer specimens were obtained from publicly available datasets and processed using Scanpy 1.11.0 in Python 3.12.6. Cells expressing fewer than 100 genes were removed, as were genes detected in fewer than 25 cells, and cells with more than 8,000 detected genes were excluded as putative doublets. No mitochondrial content cutoff was applied. Counts were normalized to 10,000 per cell and log-transformed, the 5,000 most highly variable genes were selected, total counts and the mitochondrial and ribosomal gene fractions were regressed out, and the data were scaled with a maximum value of 10 before principal component analysis.

Cell clustering was performed using the Leiden algorithm implemented in Scanpy at a resolution of 1.0. Uniform Manifold Approximation and Projection (UMAP) was used for dimensionality reduction and two-dimensional visualization of cellular populations. Batch effects among samples were corrected using BBKNN with 50 principal components.

### Cell Type Annotation

Cell clusters were annotated based on the expression of canonical lineage markers and previously published gastric cancer single-cell datasets. Major cell populations included epithelial cells, fibroblasts, T cells, B cells, myeloid cells, endothelial cells, and other stromal cell populations.

For epithelial cell analyses, malignant and non-malignant epithelial populations were distinguished based on inferred copy number variation profiles and established epithelial markers. Fibroblast subsets were further characterized using published CAF-associated gene signatures.

### Differential Gene Expression Analysis

Differentially expressed genes between clusters or experimental groups were identified using the t-test implemented in the Scanpy rank_genes_groups function, and the top 5,000 ranked genes per cluster were exported with their log fold changes and Benjamini-Hochberg adjusted P values (**Supplementary Table 6**). Heatmaps, volcano plots, and feature plots were generated using Scanpy and Matplotlib.

### Cell–Cell Communication Analysis

Cell–cell communication networks were inferred using the CellChat package. Ligand–receptor interactions were identified based on curated CellChat databases, and communication probabilities were calculated according to the CellChat workflow.

Communication strength, interaction number, signaling pathway activity, and differential interaction networks were compared between *SOX4*-high and *SOX4*-low tumors. Interaction networks were visualized using circle plots, heatmaps, and signaling pathway enrichment analyses.

### CAF Signature Analysis

CAF-related transcriptional signatures were compiled from previously published studies and are listed in full in **Supplementary Table 1**. The apCAF signature was defined by MHC class II genes (CD74, HLA-DRA, HLA-DRB1, HLA-DPA1, HLA-DPB1), consistent with the original description of this subtype, and apCAF scores were evaluated within the fibroblast compartment so that MHC class II expression by myeloid and B cells did not contribute. The three subtype gene sets share no genes. For the single-cell datasets, module scores were calculated using the Scanpy score_genes function with 50 control genes drawn from 25 expression bins. For the spatial transcriptomic data, module scores were calculated using the AddModuleScore function in Seurat on a 22-gene mouse counterpart of the same signature, in which CXCL8 was replaced by Cxcl15 because CXCL8 has no mouse orthologue and Cxcl15 is the gene assigned to CXCL8 in standard mouse to human orthologue mapping and CXCL2 was omitted because all of its probes are excluded from the Visium Mouse Transcriptome Probe Set. Every gene in the mouse set was confirmed to have an included probe in the panel. At the protein level, CXCL1 rather than Cxcl15 was assessed by immunofluorescence, because CXCL1 is the principal murine CXCR2 ligand and therefore the closest functional counterpart of CXCL8 in tissue. The genes comprising each signature are listed in **Supplementary Table 1**. CAF signature scores were compared across epithelial, fibroblast and spatial compartments to evaluate stromal activation associated with SOX4.

For selected analyses, fibroblast subtype markers and CAF-associated inflammatory signatures were also examined individually.

### InferCNV Analysis

Copy number inference was performed using infercnvpy, the Python implementation of the inferCNV method^29^, applied to the Scanpy AnnData object. Gene genomic coordinates were assigned from the reference annotation GTF. Inference was run with a window size of 100 genes and a step of 10 genes, excluding the mitochondrial chromosome, using cells from *SOX4*-low samples as the reference population. Inferred copy number profiles are therefore expressed relative to *SOX4*-low tissue rather than to a diploid normal reference.

Copy number profiles were summarized as chromosome heatmaps grouped by SOX4 status. For unsupervised analysis of the inferred profiles, principal component analysis was followed by nearest-neighbor graph construction with 15 neighbors and 50 principal components, Leiden clustering at a resolution of 1.0, and UMAP embedding. A per-cell CNV score was computed and compared between *SOX4*-high and *SOX4*-low cells.

Normalized enrichment scores (NES), nominal P values, and false discovery rates (FDRs) were calculated to identify significantly enriched biological pathways associated with SOX4 activity and fibroblast activation.

### Spatial Transcriptomic Analysis

Spatial transcriptomic profiling was performed using the 10x Genomics Visium CytAssist Spatial Gene Expression assay for formalin-fixed, paraffin-embedded (FFPE) tissue. FFPE sections of orthotopic gastric tumors from EKP control and EKP *Sox4*-knockdown mice were placed on standard glass slides and processed using the Visium CytAssist Spatial Gene Expression for FFPE kit, Mouse Transcriptome, 11 mm capture area (10x Genomics, cat. no. 1000523), according to the manufacturer’s protocol. The whole-transcriptome probe pairs were then hybridized to target mRNA and ligated. The CytAssist instrument was then used to transfer the ligated probes onto capture areas A1 and B1 of Visium slide V55M10-274. Libraries were prepared using the Visium Mouse Transcriptome Probe Set v1.0, indexed with the 10x Genomics Dual Index Kit TS Set A, and sequenced on an Element Biosciences AVITI instrument with a read configuration of 28 cycles for read 1, 50 cycles for read 2, and 10 cycles for each index read, to a total depth of 500 million paired-end reads across the two libraries.

Raw sequencing data were processed using Space Ranger v4.0.1 with the refdata-gex-mm10-2020-A mouse reference and the Visium Mouse Transcriptome Probe Set v1.0 to generate spatially resolved gene expression matrices. Fiducial and tissue alignment was performed manually in Loupe Browser and supplied to spaceranger count as a loupe-alignment file.

Processed data were imported into Seurat (v5.2.0). Spots were retained if Space Ranger called them under tissue and they carried a non-zero count, and were further filtered to between 1,000 and 9,000 detected genes with less than 5 percent hemoglobin gene content. Each section was then normalized separately with SCTransform on the Spatial assay.

The two sections were merged without batch correction, and the union of the variable features identified in each section was used for principal component analysis. Spots were clustered on a shared nearest-neighbor graph built from the first 10 principal components at a resolution of 0.2, which resolved twelve clusters, and UMAP was computed on the same 10 principal components. Cluster markers were identified with PrepSCTFindMarkers followed by FindAllMarkers using the Wilcoxon rank-sum test, restricted to positively enriched genes with a minimum detection rate of 0.05 and a log2 fold change threshold of 0.15. Clusters were annotated manually on the basis of canonical marker genes. Cluster annotation and the top marker genes for each spatial cluster are provided in **Supplementary Table 7**.

### Bulk RNA Sequencing

Total RNA was extracted from BJ fibroblasts following co-culture with control or SOX4-overexpressing GA0518 gastric cancer cells for 72 hours, in three biological replicates per condition, using the Maxwell RSC simplyRNA Cells Kit (Promega, cat. no. AS1390) on a Maxwell RSC instrument. RNA integrity was assessed prior to library preparation. Sequencing libraries were generated by Novogene using mRNA library preparation with poly(A) enrichment, in a non-directional format, and sequenced on an Illumina NovaSeq X Plus with 150-bp paired-end reads to a depth of 6 Gb of raw data per sample.

Raw sequencing reads were uploaded to the BioJupies platform and aligned using Elysium, its associated cloud alignment service, which estimates transcript abundances by pseudoalignment with kallisto v0.44 against a prebuilt index of the Ensembl human cDNA reference (Homo_sapiens.GRCh38.cdna.all, Ensembl release 90)^51^. Transcript-level estimates were summarized to gene level to produce the count matrix used for downstream differential expression analyses.

### Differential Expression Analysis of RNA-Seq Data

Differential expression analysis was performed using the BioJupies platform^51^. Raw gene counts were normalized to log10 counts per million (logCPM) by dividing each library by its total counts, multiplying by 10^6^, and applying a log10 transform. The gene expression signature was then generated by comparing the control and experimental groups using the limma R package^52^, as implemented in the BioJupies notebook generator library v1.1.7. P values were corrected using the Benjamini-Hochberg method.

Differentially expressed genes were identified based on adjusted P values and fold-change thresholds. Results were visualized using volcano plots, heatmaps, and principal component analysis (PCA).

### Functional Enrichment Analysis

For the fibroblast co-culture RNA sequencing data, enrichment analysis was performed within BioJupies using Enrichr ^51^. The 500 genes with the highest and the 500 with the lowest values in the gene expression signature were submitted as upregulated and downregulated gene sets and tested against the GO Biological Process, GO Molecular Function, and GO Cellular Component 2018 libraries, and the KEGG 2016, Reactome 2016, and WikiPathways 2016 libraries.

Significantly enriched pathways were identified based on Benjamini-Hochberg corrected *P* < 0.1 and false discovery rate correction. Enrichment results were visualized using dot plots, enrichment plots, and network diagrams.

### CUT&RUN Assays

CUT&RUN assays were performed to evaluate SOX4 chromatin occupancy and associated histone modifications using the CUTANA ChIC/CUT&RUN Kit (EpiCypher, cat. no. 14-1048) according to the manufacturer’s instructions. Briefly, GA0518 gastric cancer cells carrying either a control vector or doxycycline-inducible SOX4 were bound to concanavalin A beads and incubated with antibodies against SOX4 (Atlas Antibodies, HPA029901), H3K4me3 (EpiCypher, 13-0060), or H3K27ac (EpiCypher, 13-0059), or with the CUTANA rabbit IgG negative control antibody (EpiCypher, 13-0042), followed by targeted chromatin digestion with CUTANA pAG-MNase. Both the control vector and the doxycycline-inducible SOX4 line were treated with 1 μg/mL doxycycline for 24 hours before harvest. The histone modification antibodies are SNAP-Certified for CUT&RUN, meaning their specificity has been validated against a panel of DNA-barcoded designer nucleosomes. E. coli spike-in DNA supplied with the kit was added to every reaction for subsequent signal normalization, and the SNAP-CUTANA K-MetStat panel of DNA-barcoded designer nucleosomes was spiked into each reaction to confirm antibody specificity within the experiment. Two biological replicates were prepared for each antibody in each cell line. Antibody vendors, catalog numbers, and amounts per reaction are listed in **Supplementary Table 2**.

Sequencing libraries were generated with the NEBNext Ultra II DNA Library Prep Kit for Illumina (New England Biolabs, cat. no. E7645) with dual indexing and sequenced on an Illumina NovaSeq X Plus with 150-bp paired-end reads.

Raw sequencing data were processed on the Pluto Bio platform using the nf-core/cutandrun pipeline^53^. Reads were aligned to GRCh38 with Bowtie2 (v2.4.4), with the E. coli spike-in genome aligned in parallel for normalization, quality-control metrics were assessed, and enrichment peaks were identified using SEACR (v1.3) in stringent mode with the matched IgG library supplied as the control track^54^. Coverage tracks were normalized to the E. coli spike-in. Genome browser tracks and peak enrichment profiles were generated to visualize SOX4 binding and histone modification patterns across genomic loci of interest.

All CUT&RUN libraries were prepared together in a single batch and subsequently sequenced across two sequencing runs. The sequencing run for each library is reported in the GEO metadata.

### ATAC-seq Library Preparation and Analysis

ATAC-seq was performed to assess chromatin accessibility in gastric cancer cells. Briefly, nuclei were isolated from GA0518 cells carrying either a control vector or doxycycline-inducible SOX4, both treated with 1 μg/mL doxycycline for 24 hours before harvest, and subjected to Tn5 transposase-mediated tagmentation and library construction using the Zymo-Seq ATAC Library Kit (Zymo Research, cat. no. D5458) according to the manufacturer’s instructions. Libraries were prepared in three biological replicates per condition and sequenced on an Illumina NovaSeq X Plus with 150-bp paired-end reads.

Raw sequencing data were processed on the Pluto Bio platform using the nf-core/atacseq pipeline^53^. Reads were aligned to GRCh38 with BWA-MEM (v0.7.17). Low-quality reads, duplicate reads, and mitochondrial reads were removed, and accessible chromatin regions were identified with MACS2 (v2.2.7.1) at a false discovery rate below 0.05. A consensus peak set was then generated across libraries.

### Transcription Factor Enrichment Analysis

Transcription factor enrichment analysis was performed on genes associated with differentially accessible chromatin regions identified by ATAC-seq. Differentially accessible regions were annotated to the nearest transcription start site using HOMER annotatePeaks.pl (v4.11), and the resulting gene set was tested for over-representation of experimentally defined transcription factor target gene sets using ChEA3on the Pluto Bio platform^55^. Candidate transcription factors were ranked by FDR-corrected P value, and the complete ranked output is provided in **Supplementary Table 8**.

Candidate transcription factors associated with SOX4-dependent chromatin remodeling were selected based on enrichment rank, biological relevance, and integration with transcriptomic analyses.

### Co-immunoprecipitation Assays

Co-immunoprecipitation was performed with the Pierce Classic Magnetic IP/Co-IP Kit (Thermo Scientific, cat. no. 88804). Cells were lysed in immunoprecipitation buffer supplemented with protease inhibitor cocktail (Cell Signaling Technology, cat. no. 7012), and equal amounts of protein lysate were incubated overnight at 4°C with antibodies against SOX4, TEAD1, YAP1, or control IgG, followed by capture on protein A/G magnetic beads.

Immune complexes were washed extensively, eluted in SDS sample buffer, and analyzed by western blotting. Protein interactions were visualized using enhanced chemiluminescence and captured using a digital imaging system.

### TCGA-STAD Analysis

Gene expression profiles, clinicopathologic annotations, and survival information for patients with stomach adenocarcinoma (STAD) were obtained from The Cancer Genome Atlas (TCGA) database through publicly available repositories. Normalized RNA sequencing data and corresponding clinical information were downloaded and processed using R software.

*SOX4* expression levels were evaluated across tumor and normal gastric tissues. Associations between SOX4 expression and clinicopathologic characteristics were assessed by unpaired two-tailed Student’s t-test for two group comparisons and one-way ANOVA with post hoc multiple comparison testing for comparisons across more than two groups. Patients were stratified into SOX4-high and SOX4-low groups at a cutoff of 12.10, determined by receiver operating characteristic analysis against overall survival using the Youden index.

Kaplan–Meier survival curves were compared by the log-rank test, and univariable and multivariable Cox proportional hazards regression models were used to evaluate the prognostic significance of SOX4 expression.

For correlation analyses, Spearman correlation coefficients were calculated between SOX4 and selected target genes, CAF-associated signatures, or signaling pathway components. Gene expression distributions were visualized using boxplots, scatterplots, and heatmaps generated in R.

### GSE150290 Single-Cell RNA Sequencing Analysis

Single-cell RNA sequencing data from GSE150290 were downloaded from the Gene Expression Omnibus (GEO) database and analyzed using Scanpy. Cluster identities are listed in **Supplementary Table 9** and the marker genes defining each cluster are listed in **Supplementary Table 6**.

Following normalization, dimensionality reduction, clustering, and cell-type annotation, epithelial, fibroblast, immune, and endothelial cell populations were identified based on canonical marker genes. *SOX4* expression levels were evaluated across cell populations and individual patient samples.

For comparative analyses, samples were stratified into *SOX4*-high and *SOX4*-low groups according to epithelial *SOX4* expression levels. Differential gene expression analyses, CAF signature scoring, and cell-cell communication analyses were subsequently performed.

### Cell–Cell Communication Analysis in the GSE150290 Cohort

Ligand-receptor communication was inferred with CellChat using the full human ligand-receptor database CellChatDB.human^27^. Separate CellChat objects were constructed for the *SOX4*-high and *SOX4*-low groups, comprising 7,563 cells and 593 signaling genes in total. For each object, overexpressed signaling genes and interactions were identified, communication probabilities were computed with computeCommunProb using default settings, interactions involving cell groups with fewer than 10 cells were removed. Network centrality scores were calculated on the pathway-level network, and communication patterns were identified by non-negative matrix factorization.

The two objects were merged with mergeCellChat for direct comparison. Differential interaction numbers and strengths were visualized by circle plot and heatmap, overall information flow per signaling pathway was compared using rankNet with permutation-based statistics, and differential ligand-receptor pairs originating from the epithelial compartment were identified using netVisual_bubble. Pathways relevant to fibroblast activation, including the protease-activated receptor (PARs), CXCL, CCL, COLLAGEN, LAMININ, FN1, MIF, GALECTIN, MK, PTN, ANNEXIN, VISFATIN, ANGPTL, CLEC, CypA, EPHA, EPHB, CDH and CDH5 pathways, were examined in detail.

CellChat was used to infer ligand–receptor interactions among epithelial cells, fibroblasts, and immune populations. Communication probability, signaling pathway activity, interaction strength, and differential interaction networks were compared between *SOX4*-high and *SOX4*-low tumors. Particular attention was given to epithelial-to-fibroblast signaling pathways associated with CAF activation.

### Analysis of the EGAS00001004443 Gastric Cancer Single-Cell Cohort

Single-cell RNA sequencing data from the European Genome-Phenome Archive (EGA; accession number EGAS00001004443), previously reported in our published study^25^, were reanalyzed to investigate associations between *SOX4* expression and tumor microenvironment remodeling. Raw count matrices were processed using Seurat following standard quality-control procedures.

Cell populations were annotated using established lineage-specific markers. *SOX4* expression patterns were evaluated across epithelial, fibroblast, immune, and stromal compartments. CAF-related gene signatures, epithelial–fibroblast communication networks, and transcriptional programs associated with SOX4 activity were assessed using Seurat, CellChat, and gene set enrichment analyses.

Where indicated, results from the EGAS00001004443 cohort were integrated with findings from GSE150290 and institutional datasets to validate associations between *SOX4* expression, CAF enrichment, and tumor–stromal communication.

### Statistical Analysis

Statistical analyses were performed using GraphPad Prism 10 (GraphPad Software), R (version 4.3.0), and Python (version 3.12.6) unless otherwise specified. All software, packages, versions, and public datasets used in this study are listed in **Supplementary Table 10**.

For comparisons between two groups, an unpaired two-tailed Student’s t-test was used. For comparisons among three or more groups, one-way analysis of variance (ANOVA) followed by Tukey’s multiple-comparison test was performed. Tumor growth curves and repeated measurements over time were analyzed using two-way ANOVA with repeated measures. Data are presented as mean ± standard deviation (SD) unless otherwise indicated.

Kaplan–Meier survival curves were generated for overall survival (OS) and recurrence-free survival (RFS), and differences between groups were evaluated using the log-rank (Mantel–Cox) test. Univariate and multivariate Cox proportional hazards regression models were used to assess the prognostic significance of clinicopathologic variables and *SOX4* expression. Hazard ratios (HRs) and 95% confidence intervals (CIs) were reported where applicable.

Receiver operating characteristic (ROC) curve analyses were performed to determine optimal cutoff values and evaluate predictive performance. The optimal cutoff value was selected using the Youden index.

Correlation analyses between gene expression levels, pathway signature scores, or cell-type abundances were performed using Spearman’s rank correlation coefficient unless otherwise specified. Correlation coefficients (r) and corresponding P values were calculated using R software.

For single-cell RNA-sequencing analyses, differential gene expression between groups was performed using the t-test implemented in Scanpy. Comparisons of cell population abundance between groups were performed using the Wilcoxon rank-sum test when the distribution departed from normality and the unpaired two-tailed Student’s t-test otherwise.

Cell–cell communication analyses were performed using CellChat according to the statistical framework implemented in the CellChat package. Enrichment analysis of the fibroblast co-culture RNA sequencing data was performed with Enrichr within BioJupies, and terms were ranked by the Enrichr combined score with adjusted *P* values reported.

For the bulk RNA sequencing experiment, differential gene expression analysis was performed with limma within BioJupies, and genes with a Benjamini-Hochberg adjusted *P* value < 0.05 were considered significantly differentially expressed unless otherwise specified.

For spatial transcriptomic analyses, differential expression and cell population comparisons were performed using statistical methods implemented in Seurat. Copy number inference was performed with infercnvpy using the settings reported above.

All statistical tests were two-sided. A *P* value < 0.05 was considered statistically significant. Statistical significance is indicated as follows: ns, not significant; \**P* < 0.05; \*\**P* < 0.01; \*\*\**P* < 0.001; \*\*\*\**P* < 0.0001.

## ETHICS APPROVAL

This study involves human participants. Use of archived gastric adenocarcinoma specimens and the associated clinicopathologic data was approved by the Institutional Review Board of The University of Texas MD Anderson Cancer Center, protocol LAB01-543. Participants gave written informed consent before taking part. All animal procedures were approved by the Institutional Animal Care and Use Committee of The University of Texas MD Anderson Cancer Center, protocol IACUC---00000232-RN05.

## PATIENT CONSENT FOR PUBLICATION

Not applicable.

## CONTRIBUTORS

GZ, SSD and JAA conceived this study; GZ, KYo, SSD and JAA designed the experiments and wrote the manuscript; GZ, KYo, YF, AB, BV, MPP, SSh, JJ, MW, CB, KYa, MSS, XY and LZ carried out the experiments; GZ, ED, RWg and LW performed the bioinformatic analyses; RWt provided histopathologic evaluation of the tissue specimens; AS provided material and technical support; XT, XW and XTa contributed to proofreading of the manuscript; SSo, LW, SSD and JAA provided resources and supervision. GZ, SSD and JAA are the guarantors of the work and are responsible for the overall content. All authors reviewed and approved the final manuscript.

## DECLARATION OF GENERATIVE AI AND AI-ASSISTED TECHNOLOGIES IN THE WRITING PROCESS

During the preparation of this manuscript, the authors used Claude (Anthropic) to assist with language editing. The authors reviewed and edited the content as needed and take full responsibility for the content of the publication.

---

**Supplementary Figure S1.**
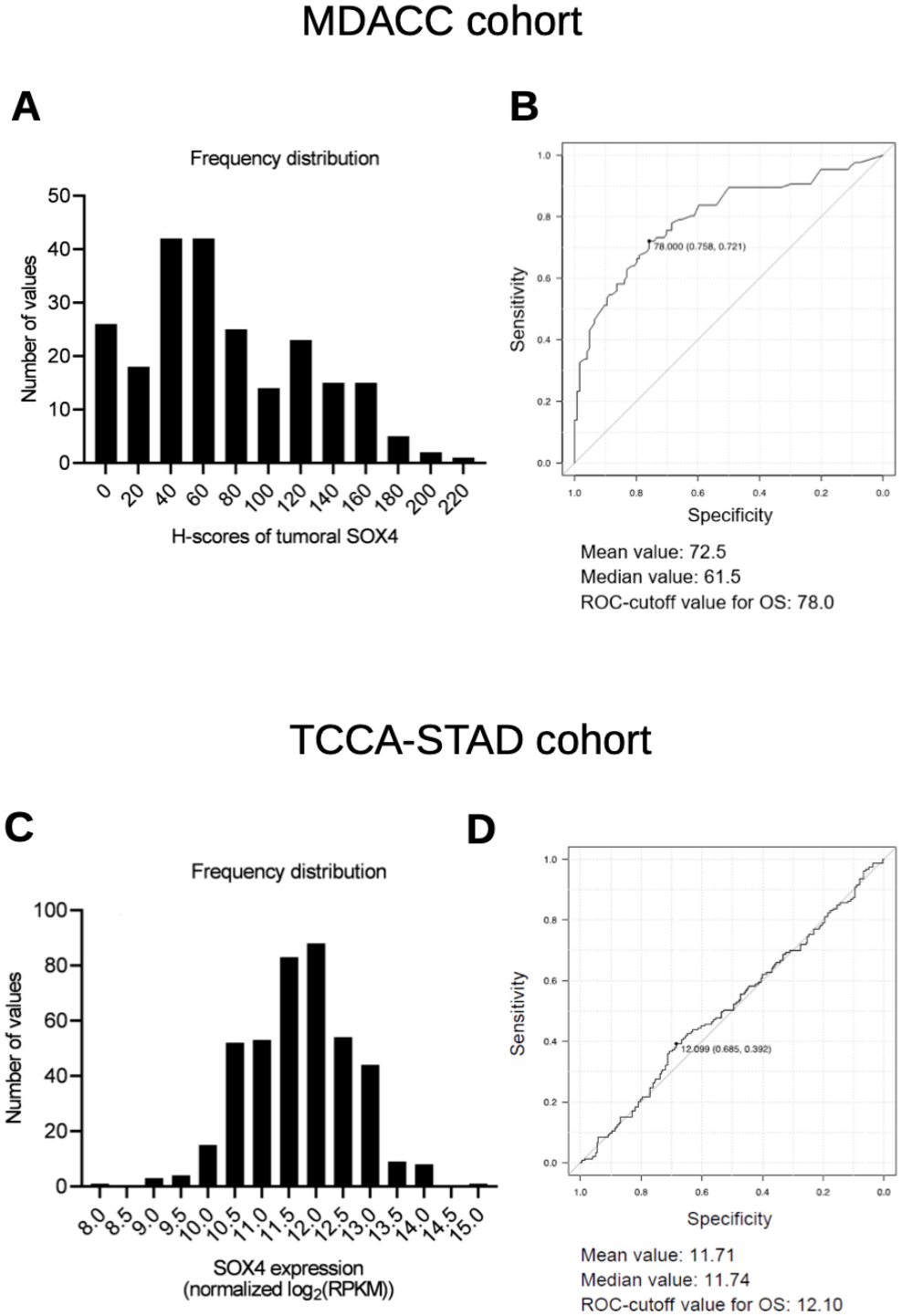
SOX4 expression distribution and cutoff selection in the MDACC and TCGA-STAD cohorts. **(A)** Frequency distribution of SOX4 H-scores across tumor samples in MD Anderson Cancer Center (MDACC) cohort. **(B)** Receiver operating characteristic (ROC) curve analysis determining the optimal cutoff value of *SOX4* expression for overall survival (OS) in MDACC cohort. **(C)** Distribution of SOX4 expression levels in TCGA-STAD cohort. **(D)** ROC curve analysis evaluating predictive performance for OS in TCGA-STAD cohort.

**Supplementary Figure S2.**
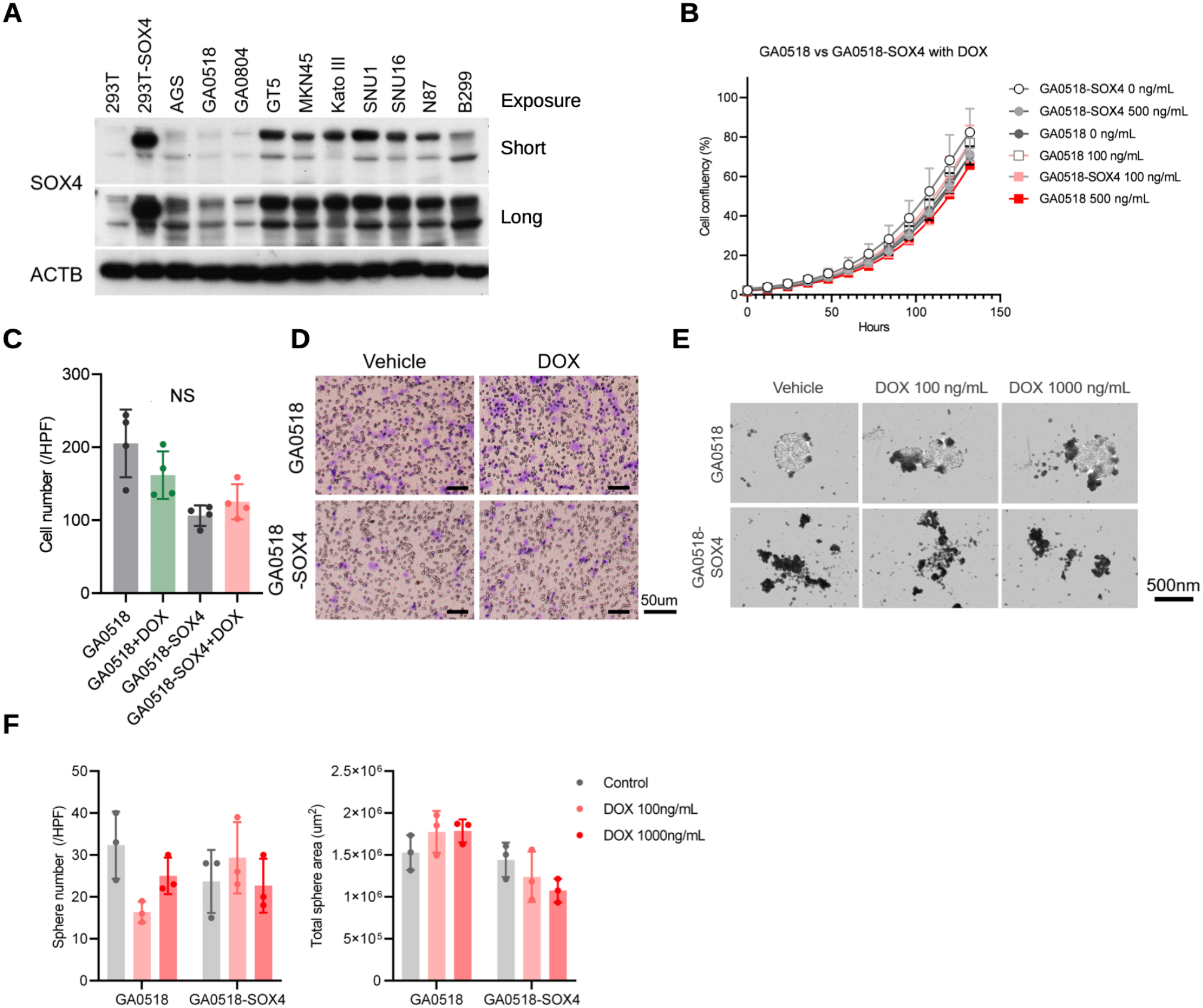
Baseline *SOX4* expression and in vitro characterization of *SOX4* overexpression in GA0518 cells. **(A)** Baseline SOX4 protein expression across a panel of gastric cancer cell lines, with ACTB used as a loading control. Short and long exposures are shown. **(B)** Real-time cell proliferation analysis of GA0518 and DOX-inducible GA0518-SOX4 cells treated with different concentrations of doxycycline (DOX). **(C)** Quantification of cell number in GA0518 and GA0518-SOX4 cells with or without DOX treatment. **(D)** Representative images of in vitro cell migration assays in GA0518 and GA0518-SOX4 cells with vehicle or DOX treatment. **(E)** Representative images of tumor sphere formation assays in GA0518 and GA0518-SOX4 cells treated with vehicle or different concentrations of DOX. **(F)** Quantification of tumor sphere number and total sphere area. Data are presented as mean ± SD. \**P* < 0.05; \*\**P* < 0.01; \*\*\**P* < 0.001; \*\*\*\**P* < 0.0001.

**Supplementary Figure S3.**
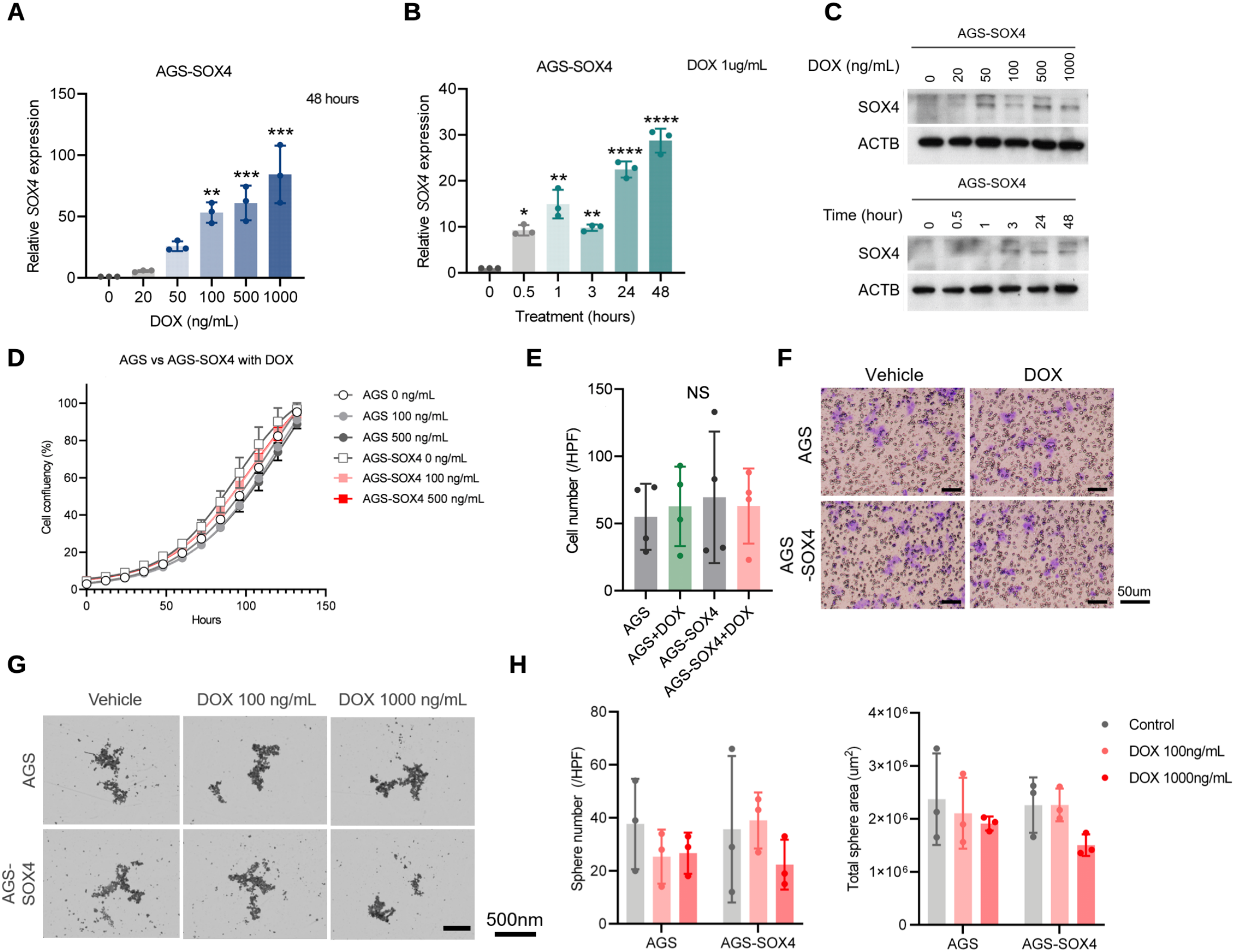
Validation of *SOX4* overexpression and in vitro characterization in AGS cells. **(A)** Relative *SOX4* mRNA expression in AGS cells following doxycycline (DOX) treatment at increasing concentrations, demonstrating dose-dependent induction. **(B)** Relative *SOX4* mRNA expression in AGS cells following DOX treatment over time, demonstrating time-dependent induction. **(C)** Western blot analysis confirming SOX4 protein induction in AGS-SOX4 cells under increasing DOX concentrations (top) and over time (bottom), with ACTB as a loading control. **(D)** Real-time cell proliferation analysis of AGS and DOX-inducible AGS-SOX4 cells treated with different concentrations of DOX. **(E)** Quantification of cell number in AGS and AGS-SOX4 cells with or without DOX treatment. **(F)** Representative images of in vitro migration assays in AGS and AGS-SOX4 cells under vehicle or DOX treatment. **(G)** Representative images of tumor sphere formation assays in AGS and AGS-SOX4 cells treated with vehicle or increasing concentrations of DOX. **(H)** Quantification of tumor sphere number and total sphere area. Data are presented as mean ± SD. \**P* < 0.05; \*\**P* < 0.01; \*\*\**P* < 0.001; \*\*\*\**P* < 0.0001.

**Supplementary Figure S4.**
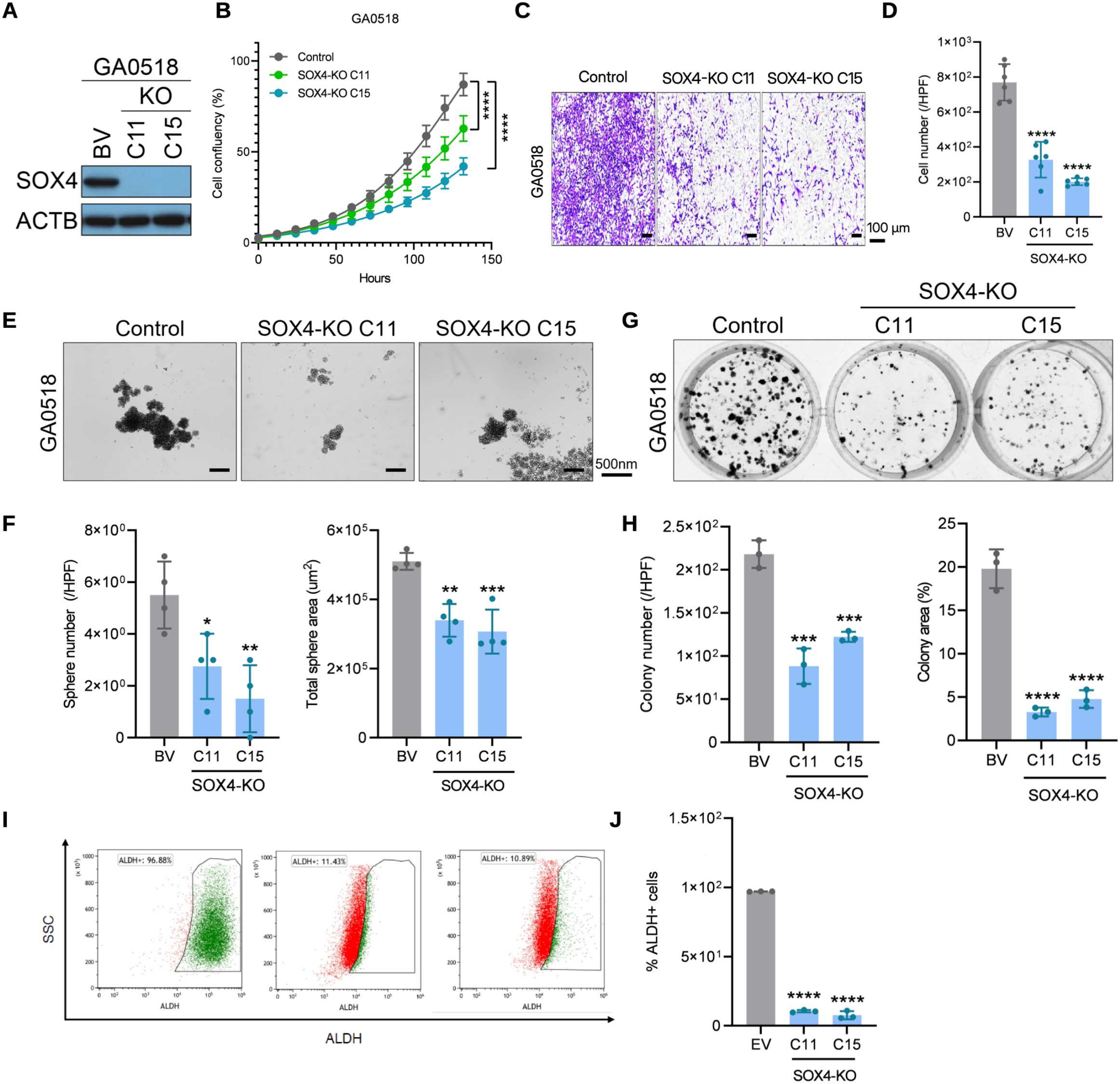
*SOX4* depletion reduces tumorigenic properties of GA0518 cells in vitro. **(A)** Western blot analysis confirming *SOX4* depletion in GA0518 *SOX4* knockout clones, with ACTB used as a loading control. **(B)** Real-time cell proliferation analysis of control and *SOX4* knockout GA0518 cells. **(C–D)** Representative images (**C**) and quantification (**D**) of in vitro migration or invasion assays in control and *SOX4* knockout GA0518 cells. **(E–F)** Representative images (**E**) and quantification (**F**) of tumor sphere formation, including sphere number and total sphere area. **(G–H)** Representative images (**G**) and quantification (**H**) of colony formation assays. **(I–J)** Representative flow cytometry plots (**I**) and quantification (**J**) of ALDH-positive cell populations in control and *SOX4* knockout GA0518 cells. Data are presented as mean ± SD. \**P* < 0.05; \*\**P* < 0.01; \*\*\**P* < 0.001; \*\*\*\**P* < 0.0001.

**Supplementary Figure S5.**
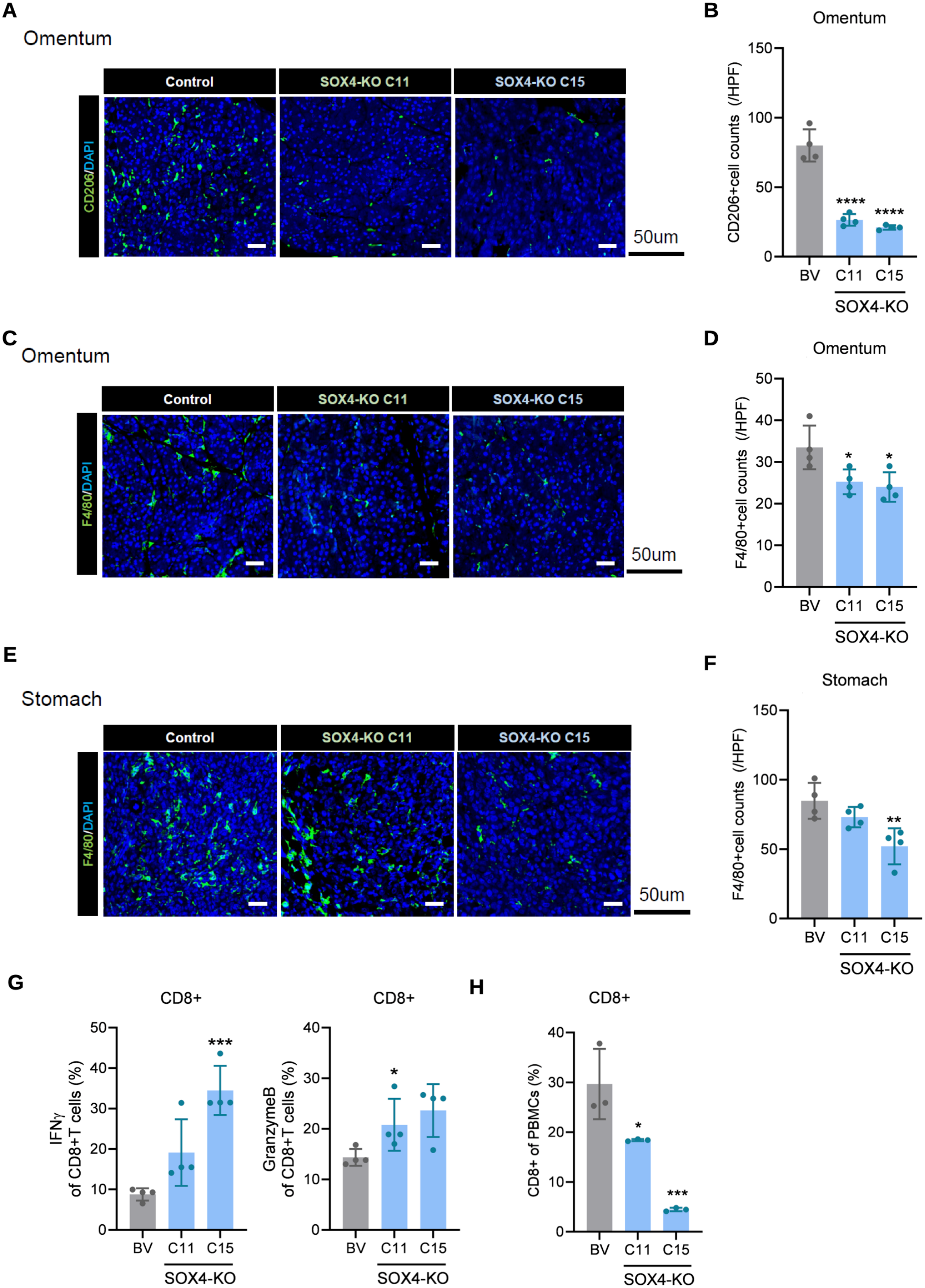
*SOX4* depletion is associated with altered macrophage and T cell states in orthotopic tumors. **(A–B)** Representative immunofluorescence images (**A**) and quantification (**B**) of CD206-positive macrophages in omental lesions from control and *SOX4* knockout tumors. **(C–D)** Representative immunofluorescence images (**C**) and quantification (**D**) of F4/80-positive macrophages in omental lesions. **(E–F)** Representative immunofluorescence images (**E**) and quantification (**F**) of F4/80-positive macrophages in gastric tumors. **(G)** Quantification of IFN-γ-positive and granzyme B-positive cells within CD8-positive T cell populations. **(H)** Quantification of CD8-positive cells in peripheral blood mononuclear cells. Data are presented as mean ± SD. \**P* < 0.05; \*\**P* < 0.01; \*\*\**P* < 0.001; \*\*\*\**P* < 0.0001.

**Supplementary Figure S6.**
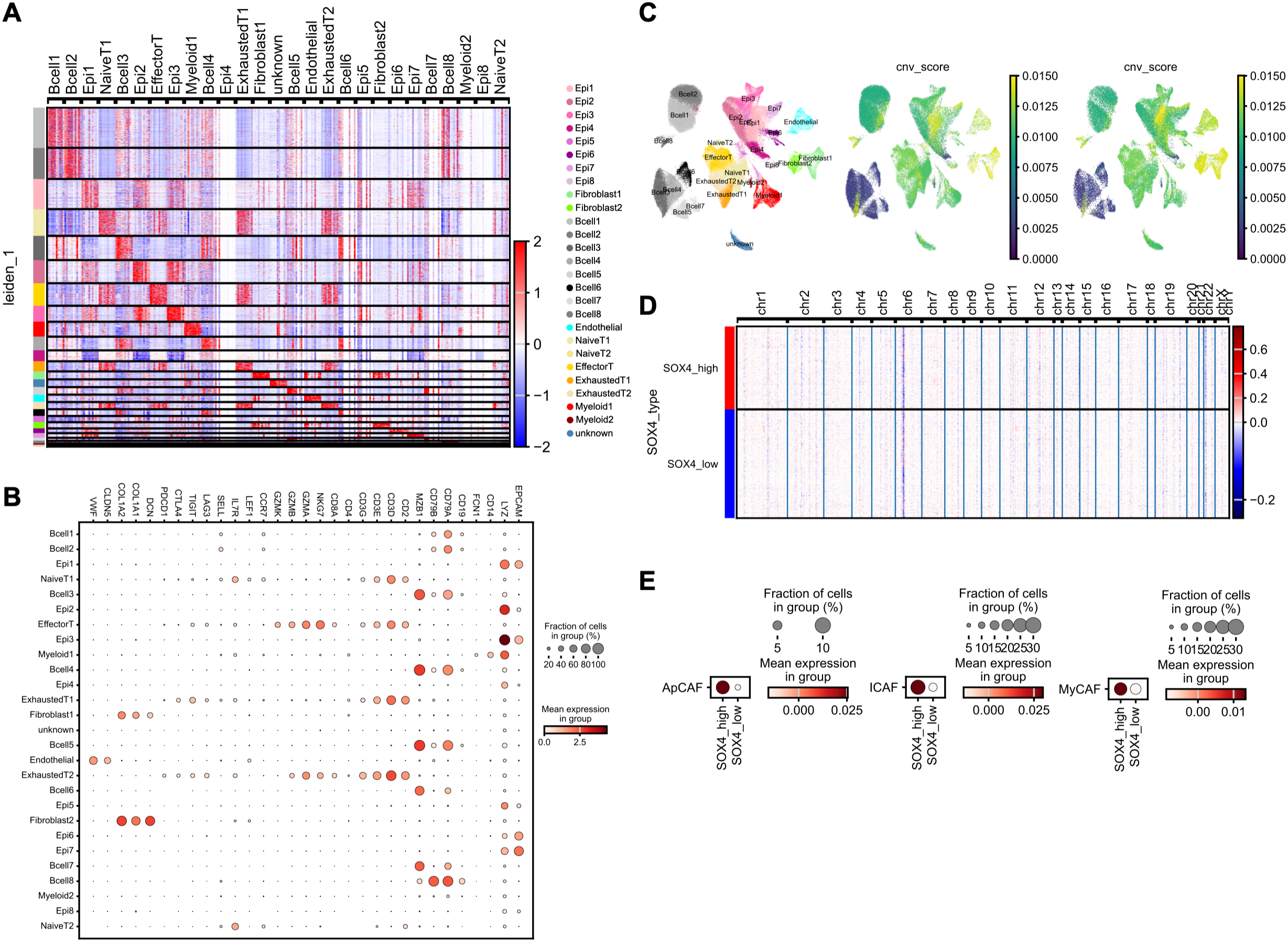
Validation of malignant epithelial cell identification and CAF enrichment analysis in GSE150290. **(A)** Heatmap showing canonical marker genes used for cell cluster annotation in GSE150290. **(B)** Dot plot showing the expression of representative marker genes across major cell populations. **(C)** Inferred copy number profiles across cell populations, computed relative to cells from *SOX4*-low samples. **(D)** Comparison of copy number variation profiles between *SOX4*-high and *SOX4*-low malignant epithelial cells. **(E)** Relative abundance of CAF subtypes, including inflammatory CAFs (iCAFs), myofibroblastic CAFs (myCAFs), and antigen-presenting CAFs (apCAFs), in *SOX4*-high and *SOX4*-low tumors. Signature genes are listed in **Supplementary Table 1**.

**Supplementary Figure S7.**
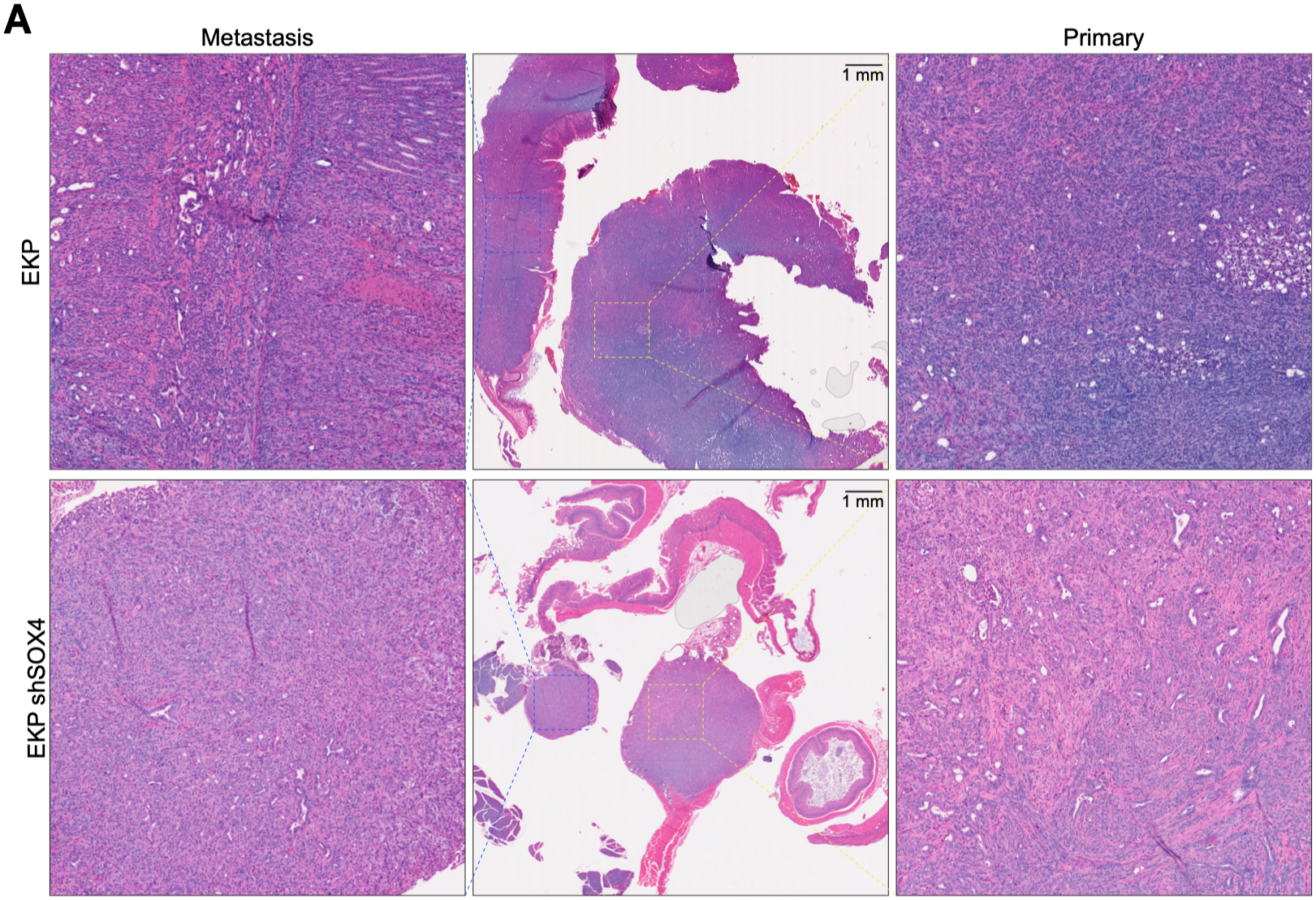
Histopathological evaluation of tissues used for spatial transcriptomic analysis. **(A)** Representative hematoxylin and eosin (H&E)-stained sections containing paired primary gastric tumors and metastatic lesions from EKP and EKP sh*Sox4* orthotopic tumors. The same tissue sections were subsequently used for Visium spatial transcriptomic profiling. Scale bars, 1 mm.

**Supplementary Figure S8.**
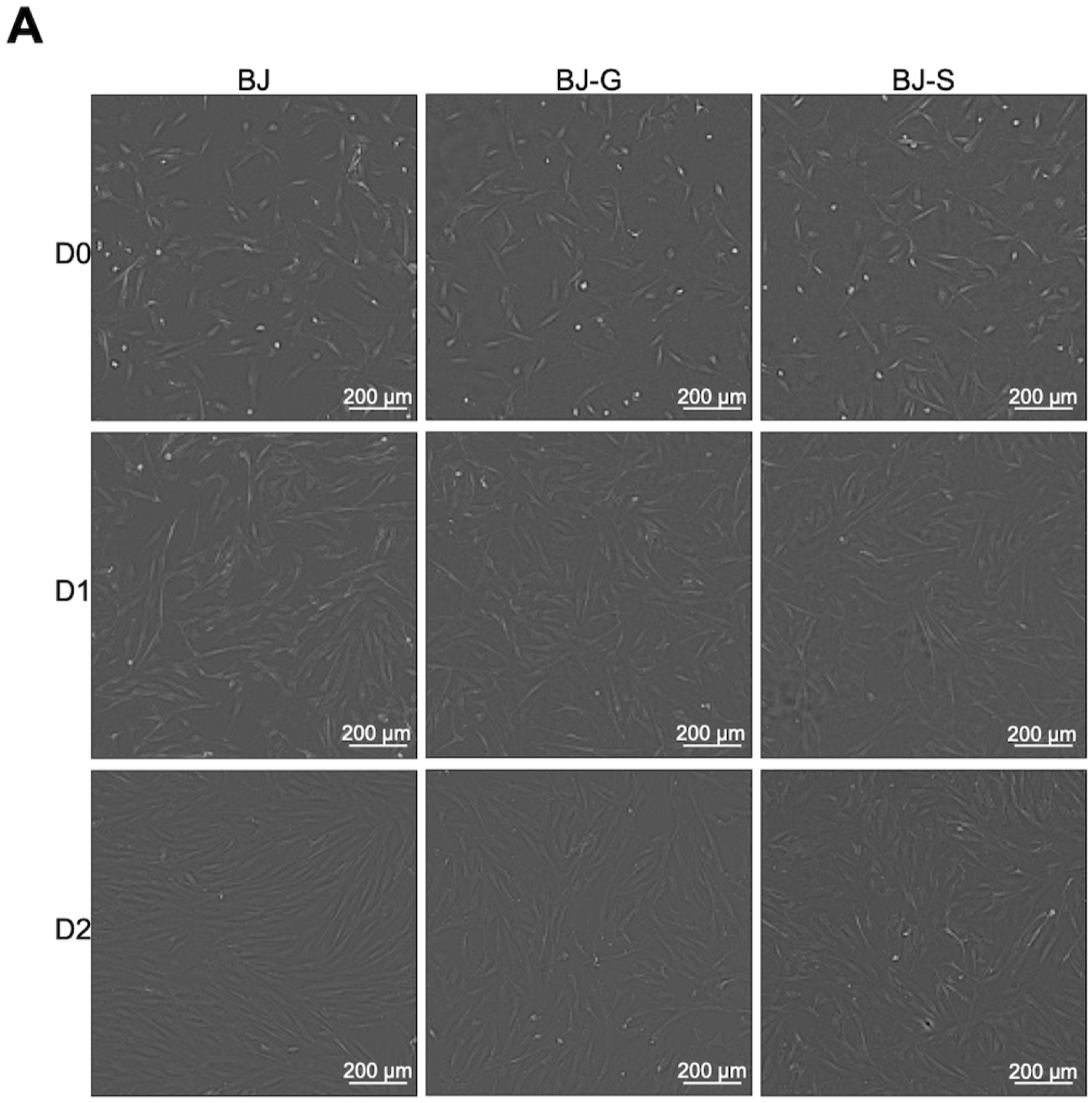
Morphological changes in BJ fibroblasts following co-culture with SOX4-overexpressing gastric cancer cells. **(A)** Representative bright-field images of BJ fibroblasts cultured alone (BJ), co-cultured with control GA0518 cells (BJ-G), or co-cultured with SOX4-overexpressing GA0518 cells (BJ-S) for the indicated durations. BJ-S fibroblasts exhibited a more disorganized and irregular morphology and lost the characteristic aligned spindle-like appearance observed in normal fibroblasts, suggesting acquisition of a CAF-like phenotype. Scale bars, 200 μm.

**Supplementary Figure S9.**
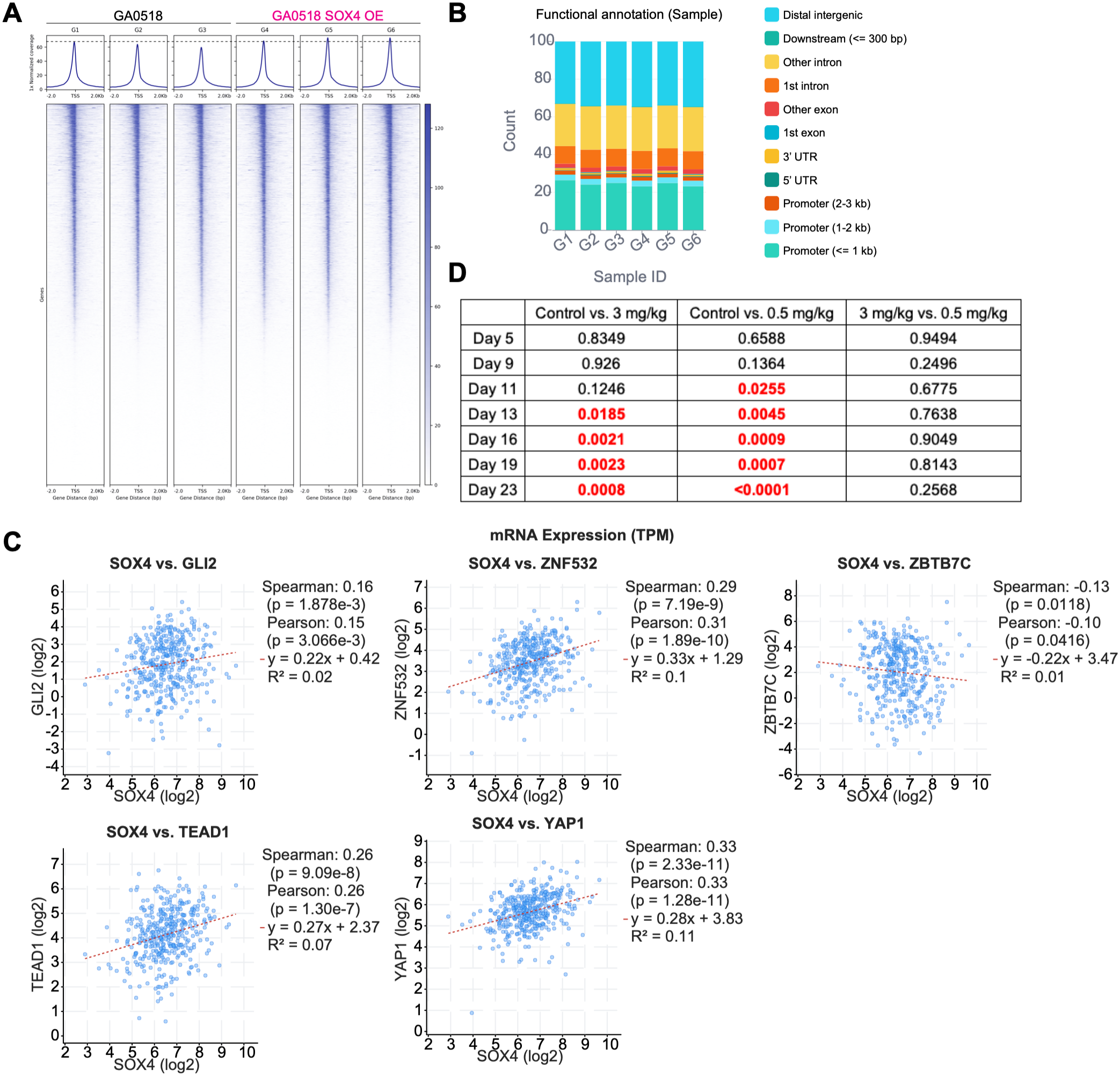
Additional analyses supporting the SOX4–YAP1/TEAD1–PRSS3–F2R signaling axis. **(A)** TSS-centered ATAC-seq metagene profiles and heatmaps (±2.0 kb) for GA0518 (G1 to G3) and GA0518 SOX4 OE (G4 to G6); 1x normalized coverage. **(B)** Percentage of ATAC-seq peaks per genomic annotation category in each library. **(C)** Correlation analyses between SOX4 and candidate transcription factors identified by transcription factor enrichment analysis, supporting the selection of TEAD1 for further mechanistic investigation. **(D)** Statistical comparisons of tumor growth curves shown in **Figure 7G** at individual time points. Significant differences between Vorapaxar-treated and control tumors emerged beginning on day 11 in the 0.5 mg/kg group and day 13 in the 3 mg/kg group and were maintained throughout the remainder of the study.

**Supplementary Figure S10.**
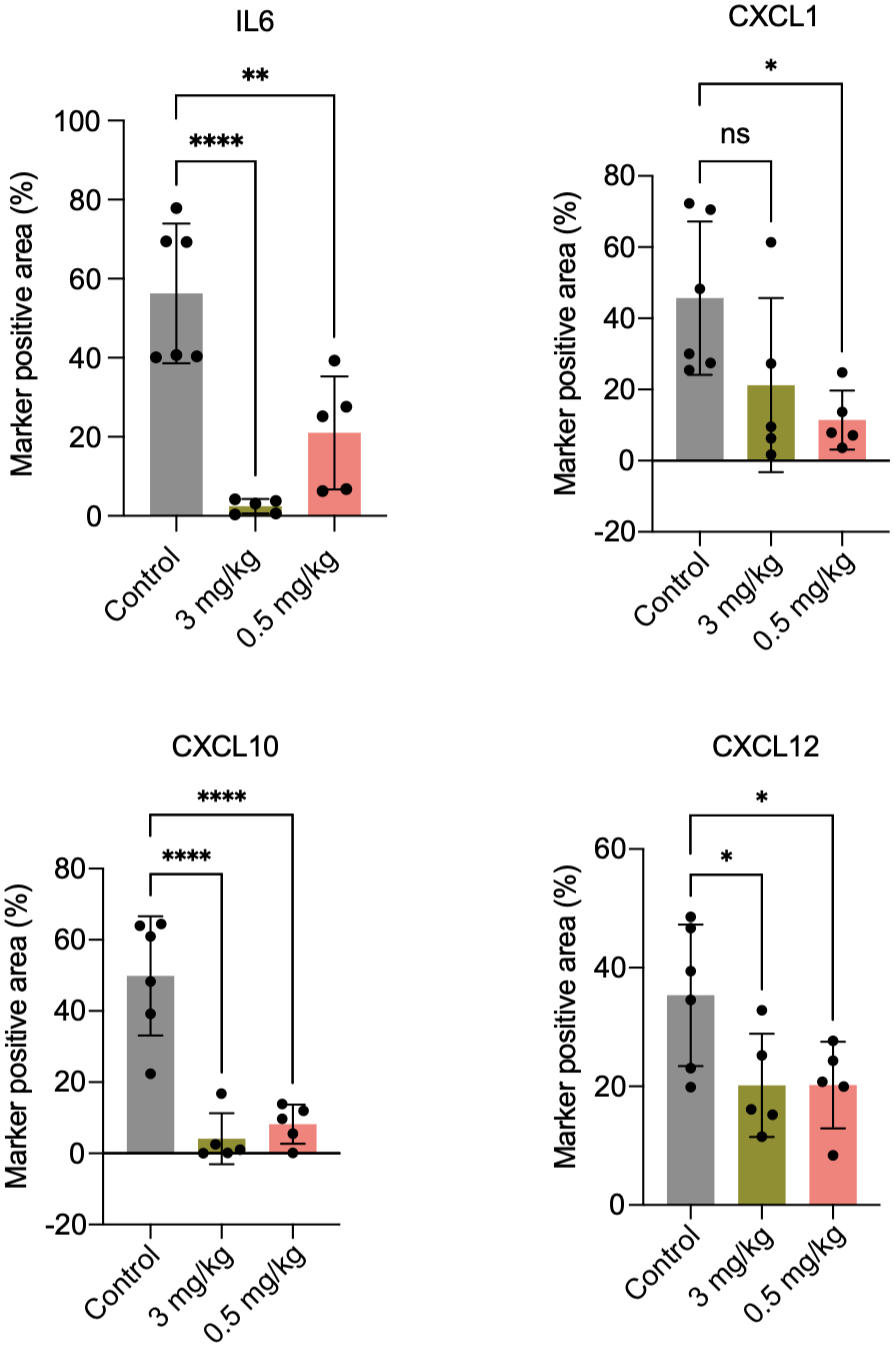
Quantification of immunofluorescence in vorapaxar treated allograft. Quantification of **Figure 7J** shows the marker positive area as a percentage of tissue area, one point per tumor, with bars indicating mean ± SD. Marker-positive area was compared across treatment groups by one-way ANOVA with Tukey post hoc multiple comparisons, with each tumor contributing one value (n = 6 control tumors and n = 5 tumors per Vorapaxar group).

